# Programmable Color and Optical Function in Engineered Living Materials

**DOI:** 10.64898/2026.12.17.774826

**Authors:** Marc Blanch-Asensio, Geisler Muñoz-Guamuro, Berina Muhović, Cao Nguyen Duong, Wilfried Weber

## Abstract

Nearly every manufactured object is colored, yet almost none produces its own color. Instead, color is introduced through dyes, pigments, or coatings, often at substantial environmental cost. Living organisms work differently, generating optical properties from genetically encoded molecules assembled as they grow. Engineered Living Materials (ELMs) could, in principle, do the same, but existing approaches have limited color diversity, lack direct genetic coupling between material assembly and coloration, and primarily rely on optical absorption or scattering. This work introduces MOSAIC (Multicolor Optics and Structure Assembled In Cells), a platform in which a genetic program in *Escherichia coli* co-produces the protein fibers that build the material and the fluorescent proteins that color it. Through single and fused fluorescent proteins, combined with strain co-cultures at defined ratios, MOSAIC generates 30 distinct colors. Beyond coloration, these materials support energy transfer between fluorophores, autonomous multicolor light emission when combined with bioluminescent bacteria, and analyte-responsive, smartphone-readable QR-code-based biosensing. Together, these capabilities establish color as a programmable property of ELMs, creating opportunities to integrate optical functions with other genetically encoded material properties.

## Introduction

Color is one of the most universal demands integrated into manufactured materials, yet it is rarely an intrinsic property of the materials themselves. In textiles, plastics, coatings, and many consumer products, color is typically introduced as a separate additive, with dyes or pigments incorporated during processing or applied to the formed material^1,2^. This separation comes at a substantial environmental cost. Life-cycle assessment identifies dyeing and finishing as the largest source of greenhouse gas emissions in apparel production, while textile dyeing is a major source of industrial water pollution^3^. In living systems, by contrast, color is not added afterwards. Optical properties emerge directly from genetically encoded molecules and architectures produced during growth, coupling material formation and coloration within the same biological process^4–6^.

We envision an ideal self-coloring material built on the same principle, making color an intrinsic property of its own structure, specified by the same instructions that produce it. Such a material should also be finely tunable across the visible spectrum and optically active, carrying a function beyond appearance. The material should further grow and self-regenerate from biomass-derived carbon under ambient conditions. Lastly, the material should remain adaptive, reprogrammable genetically rather than chemically.

Engineered living materials (ELMs), which incorporate living cells into materials that grow, respond, and adapt^7,8^, offer a credible route to these requirements. Recent efforts have expanded the functional scope of ELMs toward visually active materials. Coloration in ELMs has mainly relied on engineering microbes to produce natural pigments^9^. Examples include melanin-pigmented bacterial cellulose through the expression of a tyrosinase^10^, multicolored bacterial cellulose obtained through co-culturing with pigment-producing bacteria^11^, and fungal materials colored by incorporating engineered pigment-producing yeast^12^. Beyond pigments, structural color arising from self-organized photonic nanostructures has also been exploited in ELMs through the integration of iridescent bacteria into materials^13^. As an alternative, chromoproteins provide a genetically encoded, protein-based route to color in living systems^14,15^. Notably, the embedding of chromoprotein-expressing bacteria into hydrogel matrices led to the fabrication of colored living hydrogel fibers^16^. Fluorescent proteins, the emissive counterpart of chromoproteins, have been widely used as reporters for imaging ELMs, where they serve as fluorescent readouts rather than as a coloration strategy^17–21^. However, a recent study reported the use of fluorescent proteins to confer coloration to living building materials^22^. Fluorescent proteins have also been used as color converters in ELM-based bio-hybrid LEDs^23^.

However, there are limitations to these approaches. First, color and material formation are not genetically coupled. Color arises from a metabolite produced after growth, is provided by an additional microbe, or color-producing cells are encapsulated within a material. Second, spectral tunability is rather limited, as every reported system is based on fewer than 10 genetically encoded color variants. And third, the pigment- and chromoprotein-based colors are optically passive, capable of absorbing or scattering light but unable to emit it, while the emissive capacity of fluorescent proteins has so far been exploited only for readout or as a converter in bio-hybrid LEDs, leaving functions such as energy transfer or autonomous light generation within the material itself out of reach.

Self-assembled bacterial ELMs offer a strategy to generate living materials that produce their own matrix. Among these, ELMs based on curli fibers have emerged as a particularly versatile structural scaffold^24,25^. A foundational advance has been the Biofilm-Integrated Nanofiber Display (BIND) platform, which genetically fused peptide domains to the C-terminus of the curli subunit csgA, turning the self-assembled matrix itself into a programmable display surface^24^. Building on this display strategy, curli fibers have been engineered to sequester rare-earth elements^26^ and heavy metals such as mercury for bioremediation^27^, pattern inorganic materials within the biofilm scaffold^28^, assemble conductive^29^ and inorganic-templated nanofibers for bioelectronics^30^, form self-regenerating living hydrogels^31^, disinfect virus-contaminated water^32^, and deliver therapeutic proteins in the gut^33,34^. Furthermore, the approach is not limited to curli. In *Bacillus subtilis*, the biofilm matrix protein TasA has been engineered into 3D-printable living materials functionalized for uses including nanomaterial templating, enzyme catalysis, and living adhesion^35,36^. Common to these systems is that the biofilm matrix is genetically encoded, so its structure and function can be reprogrammed at the sequence level, making it an ideal chassis on which to engineer entirely new material properties.

Here we present MOSAIC (Multicolor Optics and Structure Assembled In Cells), a bottom-up platform in which the structural matrix of a living material and its optical properties are transcriptionally coupled. Using curli fibers as the material scaffold and a library of more than twenty single and chimeric fluorescent proteins spanning the visible spectrum, we program optical material properties at the genetic level, yielding tunable, multispectral living materials with distinct optical signatures. The material meets the criteria above; the color is intrinsic to the material rather than applied to it. Color tunability is achieved by exchanging protein modules, fusing them into chimeras, or co-culturing strains at defined ratios. Because fluorescent proteins can re-emit the light they absorb, the material is optically active rather than merely colored. Growth and coloration occur in a single incubation step at ambient temperature, without post-production dyeing, and with the capability to self-regenerate. And because cells remain alive and color production can be placed under inducible control, the material can change appearance in response to its environment.

We use MOSAIC to demonstrate resonance energy transfer, autonomous multicolor light generation, and analyte-responsive, smartphone-readable color-assisted biosensing. More broadly, this establishes optical function as an intrinsic, programmable property of ELMs, one that could be combined with orthogonal material functions to yield multifunctional living materials.

## Results

### Coupling living material formation with coloration

We engineered a genetic switch to regulate the production of both material and color modules. The material module consists of the *csgA* gene, whose expression drives the formation of curli-based living materials. The living materials were produced in *E. coli* PHL628 (*ΔcsgA*)^37^, a K-12 strain that lacks the endogenous *csgA* gene and carries the OmpR234 mutation, which enhances curli expression^38^. The color module comprises a fluorescent reporter, the expression of which modulates both the coloration and the optical properties of the living material. To transcriptionally couple the expression of both modules, we selected an IPTG-inducible switch controlling expression of a bicistronic unit encoding the structural *csgA* and the color-generating sequences (**Fig. 1a**).

**Figure 1.**
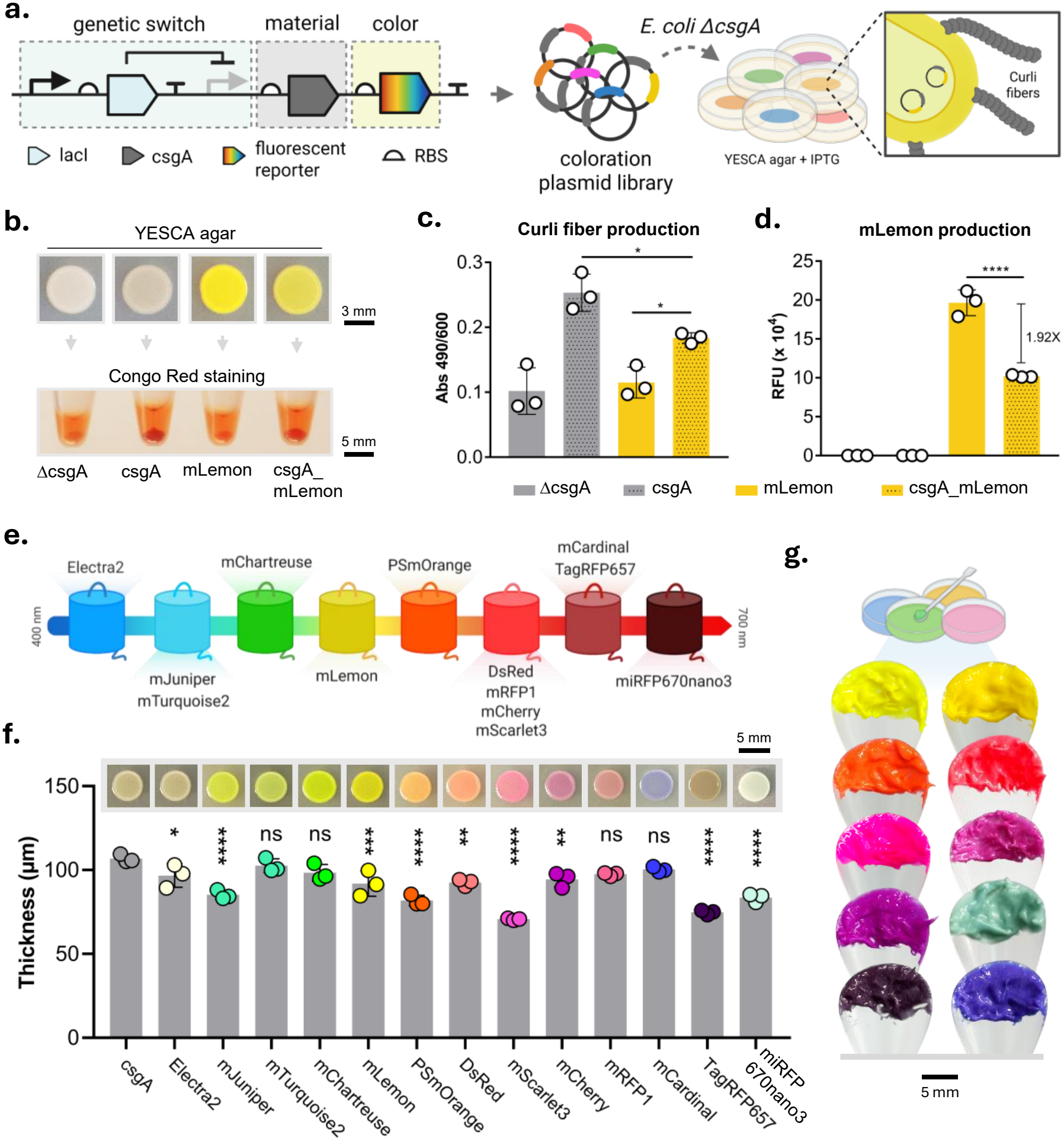
Transcriptional coupling of material and color formation in living systems. (**a**) Coupled genetic circuit. Scheme showing the genetic circuit constructed to genetically link the material formation with coloration. A single genetic switch controls expression of the *csgA* and a fluorescent reporter. Such a circuit is used to generate a coloration plasmid library to impart programmable color to curli fiber-producing living materials. (**b**) Curli detection by Congo Red. Images of living materials spotted on YESCA agar plates after 2 days of growth at 25 °C. The Congo Red staining was performed on these living materials to detect the production of curli fibers. (**c**) Curli quantification. Plot showing the quantitative Congo Red values for ΔcsgA, csgA, mLemon, and csgA_mLemon bacteria (*n* = 3, mean ± SD, one-way ANOVA followed by Tukey’s multiple-comparisons test). (**d**) Fluorescence quantification. Plot showing the yellow fluorescence emitted by ΔcsgA, csgA, mLemon, and csgA_mLemon bacteria (*n* = 3, mean ± SD, one-way ANOVA followed by Tukey’s multiple-comparisons test). (**e**) Fluorescent protein library. Scheme showing the library of thirteen fluorescent proteins, ranging from blue to NIR, selected in this study to endow living materials with coloration. (**f**) Material thickness. Plot showing the thickness of the living materials expressing the fluorescent protein library after growing on YESCA agar plates for 2 days at 25 °C (*n* = 3, mean ± SD, one-way ANOVA followed by Dunnett’s multiple-comparisons test, each strain compared to the csgA control). Images of the living materials expressing the fluorescent protein library are shown on top of each bar. (**g**) Colored living materials. Images of the colored living materials. Bacteria were grown on YESCA agar plates for 3 days at 25 °C before imaging under ambient light. Left column (top to bottom): mChartreuse, PSmOrange, mScarlet3, mCherry, and TagRFP657. Right column (top to bottom): mLemon, DsRed, mRFP1, miRFP670nano3, and mCardinal. Statistical significance is denoted as: ns (not significant), * (*p* <0.05), ** (*p* <0.01), *** (*p* <0.001), and **** (*p* <0.0001).

To quantify the trade-offs associated with simultaneous co-expression of both modules under a single regulatory switch, we generated strains carrying plasmids encoding neither module (ΔcsgA), only the color module (mLemon fluorescent protein^39^), only the material module (csgA), and both modules (csgA_mLemon). After spotting on YESCA agar and incubating for 2 days, strains expressing mLemon displayed visible bright yellow coloration (**Fig. 1b**). The production of curli fibers was quantified via the Congo Red spin-down assay, and as expected, only the strains expressing csgA exhibited the Congo Red binding indicative of curli fiber production (**Fig. 1b**). Quantitative analysis revealed a 27.5% reduction in redness intensity in the csgA_mLemon strain relative to the csgA-expressing strain, which indicated a lower amount of curli fibers (**Fig. 1c**). In parallel, fluorescence measurements showed a similar trend as mLemon expression was 1.92X higher for the mLemon-expressing strain compared to the csgA_mLemon strain (**Fig. 1d**). We subsequently evaluated the mechanical properties of the living materials by measuring their storage modulus (G*′*) following growth in transwell systems placed on top of YESCA agar plates (Fig. S1a). The csgA and csgA_mLemon strains exhibited significantly higher *G′* values, 10 and 7.5 kPa, respectively, whereas the ΔcsgA strain exhibited a *G′* of 2.5 kPa (Fig. S1b). Post-measurement visual inspection further revealed that only the csgA-expressing strains maintained their structural identity and did not rupture during testing (Fig. S1c). Despite these expression trade-offs, simultaneous expression of both modules remained robust and readily detectable, demonstrating the feasibility of coupling material assembly and functional coloration under a single switch^40,41^.

Having coupled color and material formation, we next sought to generate a broader palette of genetically encoded colors to expand the range of functional and material properties accessible from a single genetic platform. To that end, we cloned a wide spectrum of genes encoding fluorescent proteins spanning from blue to near-infrared (NIR) (**Fig. 1e**). The library comprises thirteen fluorescent proteins: the blue Electra2^42^ (El), the cyan mTurquoise2^43^ (mTurq) and mJuniper^39^ (mJu), the green mChartreuse^39^ (mCha), the yellow mLemon^39^ (mLe), the orange PSmOrange^44^ (mOra), the red mCherry^45^ (Cher), DsRed^46^, mScarlet3^47^ (mSc), and mRFP1^48^, the far-red mCardinal^49^ (mCar) and TagRFP657^50^ (TagRFP), and the NIR miRFP670nano3^51^ (miRFP). For simplicity, the living materials are termed according to the fluorescent protein they express, yet all constructs bicistronically co-express the material-forming *csgA* gene together with the corresponding fluorescent reporter.

After spotting the engineered strains on YESCA agar and incubating for 2 days at 25 °C, they produced a palette of visually distinct living materials, except for the Electra2 strain (**Fig. 1f**). We characterized the thickness of the living materials using optical coherence tomography (OCT). Interestingly, several fluorescent proteins produced significant differences in the living material thickness compared to the csgA control strain, indicating that the fluorescent proteins systematically modulate living material thickness (**Fig. 1f** and Fig. S2). Importantly, the extension of this library offers the possibility of selecting high-performance fluorescent reporters while tuning the thickness of the living material. For instance, among cyan-emitting reporters, mTurquoise2 generated substantially thicker living materials than mJuniper, highlighting how fluorescent reporters can be selected based on both spectral and structural performance criteria.

To properly visualize and capture the colors of the palette of the living materials, we incubated the strains that produced the most distinct coloration in YESCA agar and collected the living materials after 3 days of growth. Ten strains exhibited unique and bright coloration (**Fig. 1g**). Note that the *HO1* gene, encoding a heme oxygenase, was cloned downstream of miRFP670nano3 along with an additional RBS, as the chromophore requires biliverdin to fluoresce.

Finally, to explore the living factor that distinguishes ELMs from inert materials, we tested whether the colored living materials could regenerate their optical function after photobleaching (Fig. S3a). The bleached signal recovered over time through regrowth and synthesis of additional fluorescent proteins, whereas heat-inactivated materials that were also photobleached did not recover (Fig. S3b and Fig. S3c). Consistently, the photobleached living materials visibly regained their color after regrowth under inducing conditions, comparable to untreated controls (Fig. S3d). This demonstrates that the optical function can self-regenerate in living materials, unlike in inert materials based on proteins or dyes.

Overall, these results establish a diverse, self-regenerating library of genetic colors that yield high-level coloration in living materials.

### Programming color in living materials

We next explored two complementary strategies to further expand the palette of colors in living materials. The first strategy acts at the DNA level via the generation of fluorescent protein fusions, thus potentially yielding additional colors. While the translational fusion of fluorescent proteins is well established for applications such as FRET-based biosensors^52,53^, its use to expand the color palette of living systems has, to our knowledge, remained largely unexplored. Toward that end, nine double fusions and one triple fusion were generated (**Fig. 2a**). Because each fusion places two or three reporters within the same cell, we first confirmed that our imaging settings could resolve each reporter pair without spectral crosstalk or bleed-through. Accordingly, co-cultures of the corresponding single-reporter strains were imaged, and the signals resolved into separate cells (Fig. S4). We then characterized the fusions. AlphaFold3^54^ was employed to guide the design of the fluorescent protein fusions by evaluating the compatibility of the selected fusion designs and linker lengths that would maintain the canonical β-barrel fold. The predicted structures indicated appropriate folding of all double fusions (**Fig. 2b** and Fig. S5) and the triple fusion (**Fig. 2d**), demonstrating that a short linker of 3 amino acids was sufficient to connect the proteins while preserving their structural integrity. When imaged under the same settings, the fusions showed the two reporter signals colocalized within single cells, confirming their production as a single fusion protein. Moreover, each reporter displayed its expected fluorescence, indicating that the fusions were not impairing the functionality of the reporters (**Fig. 2c**, **2e**, and Fig. S5). More interestingly, all the fusions resulted in novel, bright colors (**Fig. 2f**), establishing translational fusion as a successful strategy to generate new coloration in living materials.

**Figure 2.**
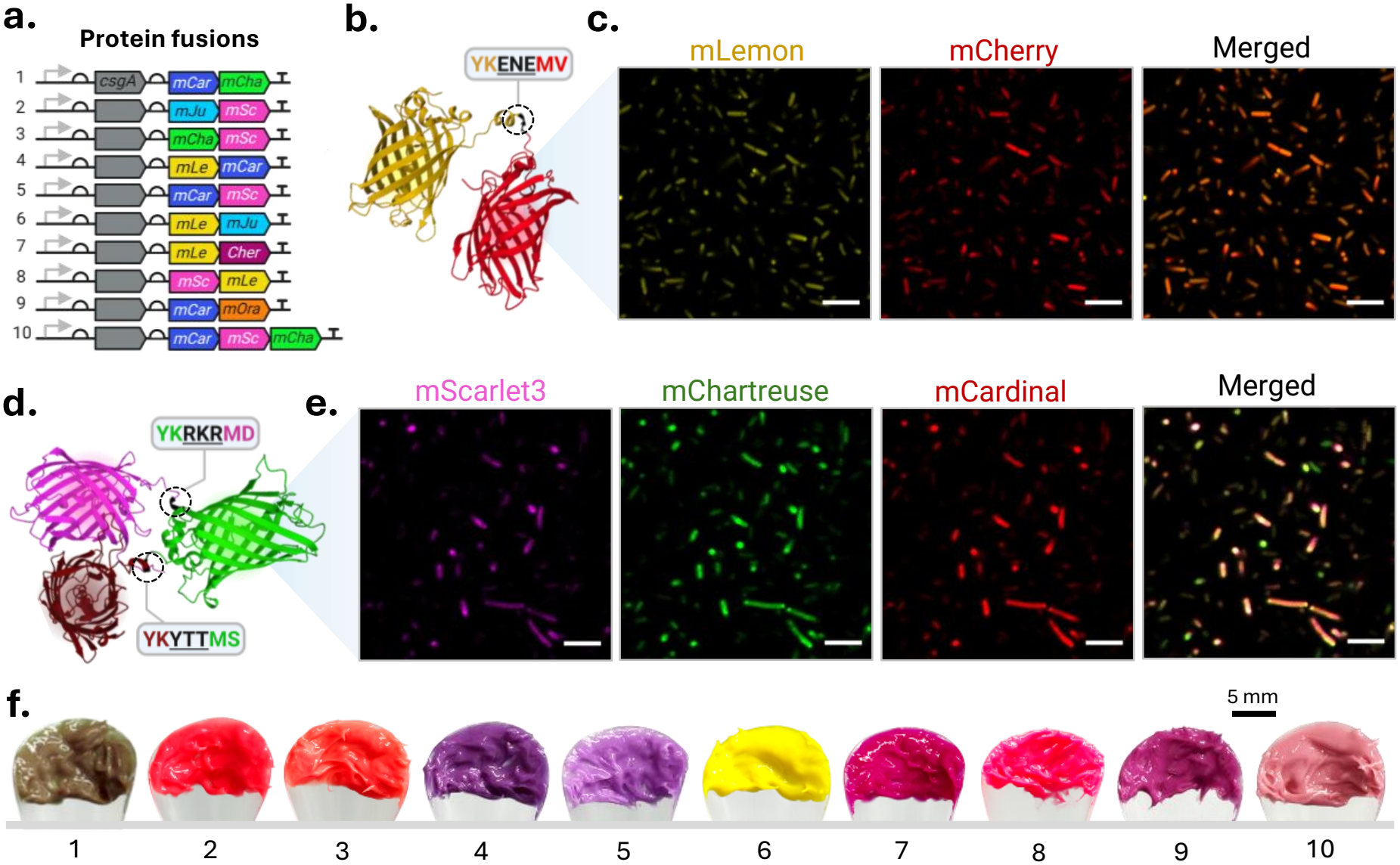
Programming color in living materials via fluorescent protein fusions. (**a**) Chimeric fusion library. Illustration showing all the genetic fusions generated in this study. (**b**) Double fusion structure. AlphaFold3 protein structure prediction of the mLemon:mCherry fusion protein. (**c**) Double fusion fluorescence. Fluorescence microscopy pictures of mLemon:mCherry-expressing living materials, showing the mLemon channel, the mCherry channel, and the merged image. Scale bars = 5 µm. (**d**) Triple fusion structure. AlphaFold3 protein structure prediction of the mChartreuse:mScarlet3:mCardinal fusion. (**e**) Triple fusion fluorescence. Fluorescence microscopy pictures of mChartreuse:mScarlet3:mCardinal-expressing living materials, showing the mScarlet3 channel, the mChartreuse channel, the mCardinal channel, and the merged image. Scale bars = 5 µm. (**f**) Fusion color palette. Images of colored living materials expressing fluorescent protein fusions. The number next to each color matches the genetic circuit in (a). Bacteria were grown on YESCA agar plates for 3 days at 25 °C before imaging under ambient light.

The second strategy is implemented at the cell level and involves the co-culturing of colored strains (**Fig. 3a**). Co-culturing offers high flexibility, as it allows the use of different culturing ratios and multiple strains simultaneously, as well as the use of the natural color of non-colored bacteria to leverage the creation of new colors. This strategy successfully produced novel coloration in living materials, including distinct shades of brown, green, and grey, that were not observed with single and fusion reporters (**Fig. 3b**).

**Figure 3.**
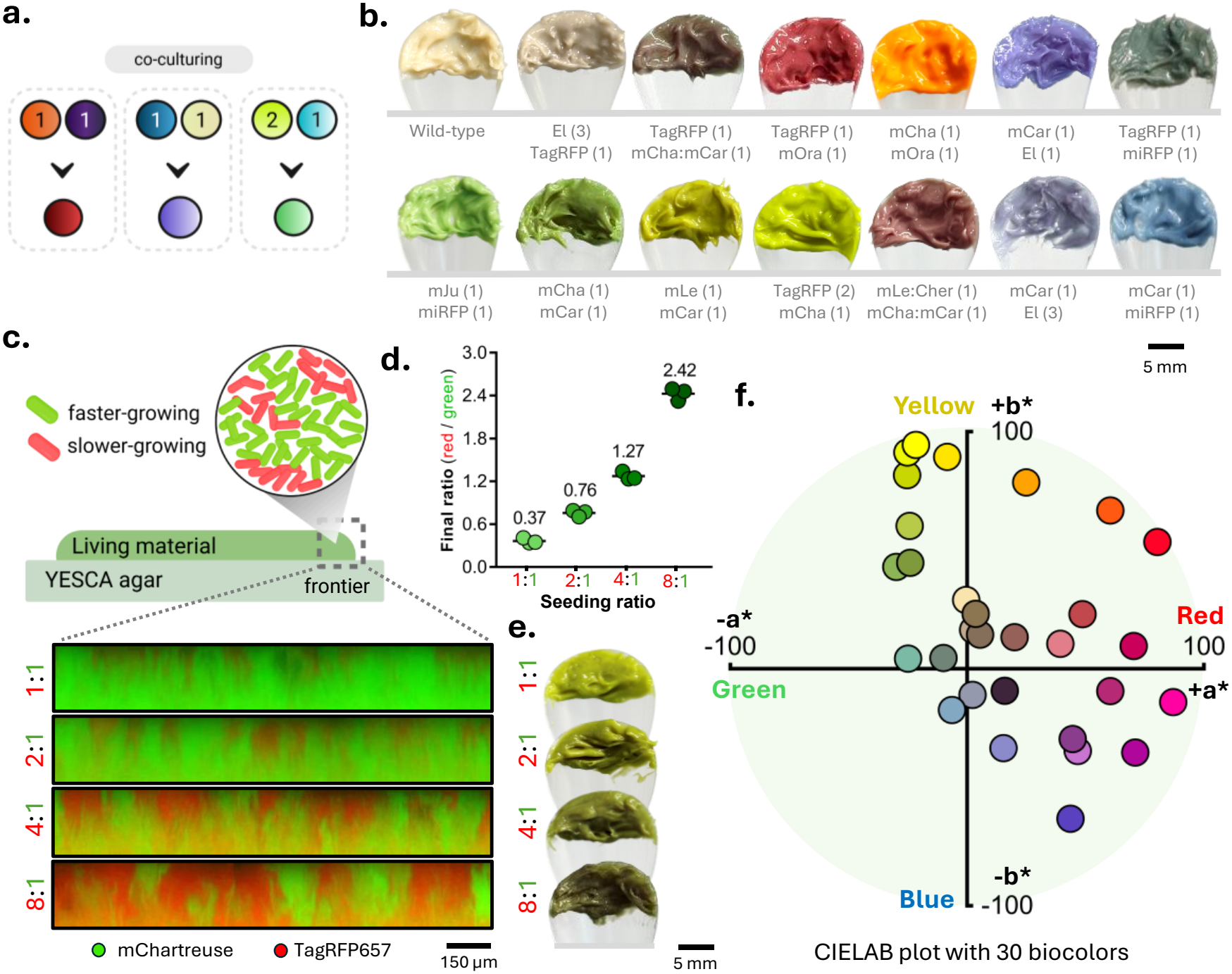
Programming color in living materials via co-culturing. (**a**) Co-culturing strategy. Scheme showing the expansion of the color palette by co-culturing of multiple colored living materials together. (**b**) Co-culture color palette. Color palette obtained via the co-culturing of multiple colored living materials grown on YESCA agar plates for 3 days at 25 °C and imaged under ambient light. The strain combinations and their seeding ratios (in parentheses) are indicated below each image. (**c**) Strain composition at the frontier. Scheme showing a living material based on a faster- and a slower-growing strain (mChartreuse and TagRFP657, respectively). Below are shown the fluorescence microscopy images of the living material frontiers based on the 1:1, 2:1, 4:1 and 8:1 seeding ratios. (**d**) Final strain ratios. Observed final ratios of the four seeding ratios (*n* = 3, mean ± SD). (**e**) Color from seeding ratios. Color palette of the 1:1, 2:1, 4:1 and 8:1 seeding ratios. Images were taken under ambient light after 3 days of growth at 25 °C in YESCA agar. (**f**) CIELAB color map. Distribution (a* vs b*) of 30 biocolors (shown in Fig. 1, 2 and 3) produced via single fluorescent proteins, fusion fluorescent proteins, or co-cultures of multiple strains. Each point is colored according to its biocolor. The annotated version and the coordinates of each color are provided in Table S4 and Fig. S8a. Abbreviations: El, Electra2; mCha, mChartreuse; mCar, mCardinal; mLe, mLemon; Cher, mCherry; mJu, mJuniper; mOra, PSmOrange; TagRFP, TagRFP657; miRFP, miRFP670nano3. Fusion proteins are denoted with a colon (e.g., mCha:mCar).

Nevertheless, obtaining a target color by co-culturing is not simply a matter of the seeding ratio. Our results on the living material thickness (**Fig. 1f**) suggested that the strains differ in their growth rates. This is consistent with previous reports that fluorescent proteins, despite sharing a highly conserved β-barrel fold, can impose notably different metabolic burdens on the host and thereby differentially affect bacterial growth^55^. Hence, when two strains with different growth rates are co-cultured, the faster-growing strain progressively outcompetes the slower one, so that the final population ratio in the mature material deviates from the initial seeding ratio. We observed this when a slower-growing strain (TagRFP657) was co-cultured with a faster-growing strain (mChartreuse) across 1:1, 2:1, 4:1, and 8:1 ratios. The growth-driven divergence was immediately apparent at the living material frontier, where fluorescence imaging showed the two strains segregating into demixed sectors. The faster strain visibly dominated and was enriched at the expanding edge (**Fig. 3c**, Fig. S6 and Fig. S7), in line with previous studies on competition at the expanding frontiers in bacterial colonies^56,57^. This dominance was further quantified by flow cytometry. Despite equal (1:1) seeding, the final ratio was only 0.37 (red/green; **Fig. 3d**). Progressively over-seeding the slower strain compensated for this disadvantage, with an 8:1 seeding ratio required to reach a red-dominated material (final ratio 2.42; **Fig. 3d**). The effect was also noticeable in the resulting color of the living materials, shifting from a clear green (1:1) to a dark green (8:1) (**Fig. 3e**).

Altogether, these two complementary strategies yielded a wide range of colors that, mapped onto the CIELAB color space, were broadly distributed across the gamut (**Fig. 3f**). An annotated version of this plot, together with the corresponding lightness distribution, is provided in Fig. S8a and Fig. **S**8b. The individual colors are shown in Fig. S8c, and the coordinates of each color in Table S4.

### Tuning fluorescence of living materials by combinations of fluorescent proteins

We next investigated whether combinations of fluorescent protein fusions could confer tunable fluorescence properties to the living materials by Förster resonance energy transfer (FRET) or emission and re-absorption of light. To explore this, we first created an additional protein fusion based on Electra2 and mChartreuse (Electra2:mChartreuse). Next, living materials expressing Electra2:mChartreuse and mJuniper:mLemon fusions were illuminated with violet light, whereas the ones expressing the mLemon:mScarlet3 and mLemon:mCherry fusions were exposed to blue light, and their emission was examined by eye. Several fusions produced a visible shift in emission color relative to the excitation, converting violet light into green-yellow (**Fig. 4a**) or blue light into red (**Fig. 4b**), indicating light conversion at the macroscopic scale.

**Figure 4.**
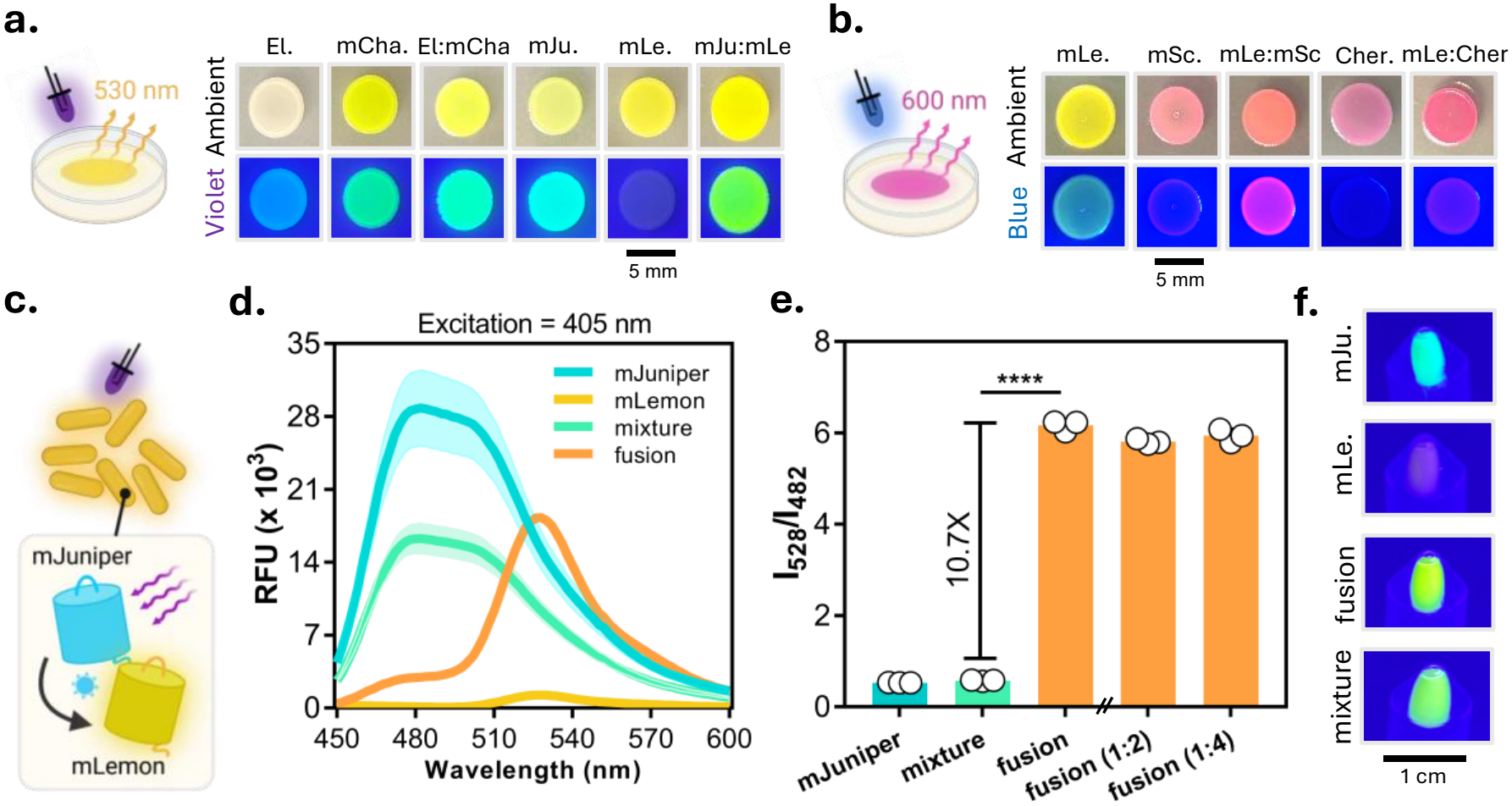
Visualizing fluorescence and FRET in living materials. (**a**) Yellow fluorescence under violet light. Scheme showing yellow fluorescence (530 nm) emission from living materials under violet light (405 nm). Images of colored living materials when illuminated with ambient (top) and violet light (bottom; 405 nm, exposure time = 1/60 s). (**b**) Red fluorescence under blue light. Scheme showing red fluorescence (600 nm) emission from living materials under blue light (460 nm). Images of colored living materials when illuminated with ambient (top) and blue light (bottom; 460 nm, exposure time = 1/60 s). (**c**) FRET fusion concept. Illustration showing the energy transfer between mJuniper and mLemon when both proteins are fused to each other. (**d**) Emission spectra. Plot showing the emission spectra of mJuniper, mLemon, mJu:mLe (fusion), and a 1:1 co-culture (mixture) of mJuniper and mLemon strains when excited with 405 nm light (*n* = 3, mean (solid line) ± SD (shaded area)). (**e**) FRET quantification. Acceptor to donor emission ratios of the mJuniper, mixture, fusion, and the 1:2 and 1:4 dilutions of the fusion (*n* = 3, mean ± SD, one-way ANOVA followed by Tukey’s multiple-comparisons test, **** (*p* <0.0001)). (**f**) Concentrated pellets. Images of mJuniper, mLemon, fusion, and mixture-based living materials after centrifugation, imaged under violet light (405 nm, exposure time = 1/21 s).

We focused our mechanistic analysis on the mJuniper:mLemon fusion, which offered the cleanest system to demonstrate energy transfer, as mLemon is negligibly excited at 405 nm, so any yellow emission under violet excitation can be unambiguously attributed to transfer from the mJuniper donor rather than to direct excitation of the acceptor (**Fig. 4a** and **4c**). To confirm the FRET effect, we resuspended the living materials and compared the emission spectra of the fusion and the appropriate controls under 405 nm excitation. The fusion showed markedly enhanced emission in the acceptor region (∼528 nm) and reduced emission in the donor region (∼482 nm), consistent with donor-to-acceptor energy transfer. Critically, a co-culture of separate mJuniper- and mLemon-expressing strains behaved almost identically to the donor alone, showing negligible acceptor emission (**Fig. 4d**). To quantify the FRET effect, we calculated the ratio of acceptor to donor emission (I_528_/I_482_). The fusion exhibited a ratio 10.7X higher than the mixture, which remained at donor-only levels (**Fig. 4e**). Because energy transfer is intramolecular, it should be independent of sample concentration, whereas radiative re-absorption is concentration-dependent. The ratio remained constant across a dilution series of the fusion (**Fig. 4e**), confirming that the sensitized emission arises from genuine FRET rather than from re-absorption. In addition, direct excitation of the acceptor confirmed that functional mLemon was present at comparable levels in both the mixture and the fusion, and absent in the mJuniper-only control, thus ruling out differences in acceptor abundance as the cause of the enhanced sensitized emission observed in the fusion (Fig. S9a).

Finally, we examined how acceptor emission could arise when the donor and acceptor are produced in separate cells. Because FRET is restricted to the nanometer-scale proximity, it cannot operate across micrometer distances between cells, so any acceptor emission in a mixture must instead arise from radiative re-absorption, which is the absorption and re-emission of donor-generated light by acceptor molecules in neighboring cells. When the mJuniper and mLemon-expressing strains were grown together as a living material, acceptor emission was poorly captured under violet light, consistent with the absence of molecular proximity between donor and acceptor (Fig. S9b). However, when the living materials were concentrated, yellow acceptor fluorescence became detectable from the bacterial pellets (**Fig. 4f**), indicating that radiative re-absorption becomes significant at high cell density. This concentration-dependent behavior distinguishes intercellular re-absorption from the concentration-independent FRET occurring within the fusion.

### Autonomous multicolor light emission in living materials

The re-absorption observed in the mixture of two fluorescent strains at high cell density (**Fig. 4f**) indicated that light emitted by one bacterial population could be absorbed and re-emitted by another, owing to the high expression levels of the fluorescent reporters in these living materials. We reasoned that this intercellular light conversion could be harnessed for autonomous multicolor light emission if the external excitation source were replaced by a biological one. We therefore envisioned a division-of-labor (DOL) strategy in which one strain acted as a light producer and a second strain, expressing a fluorescent reporter, as a light converter (**Fig. 5a**).

**Figure 5.**
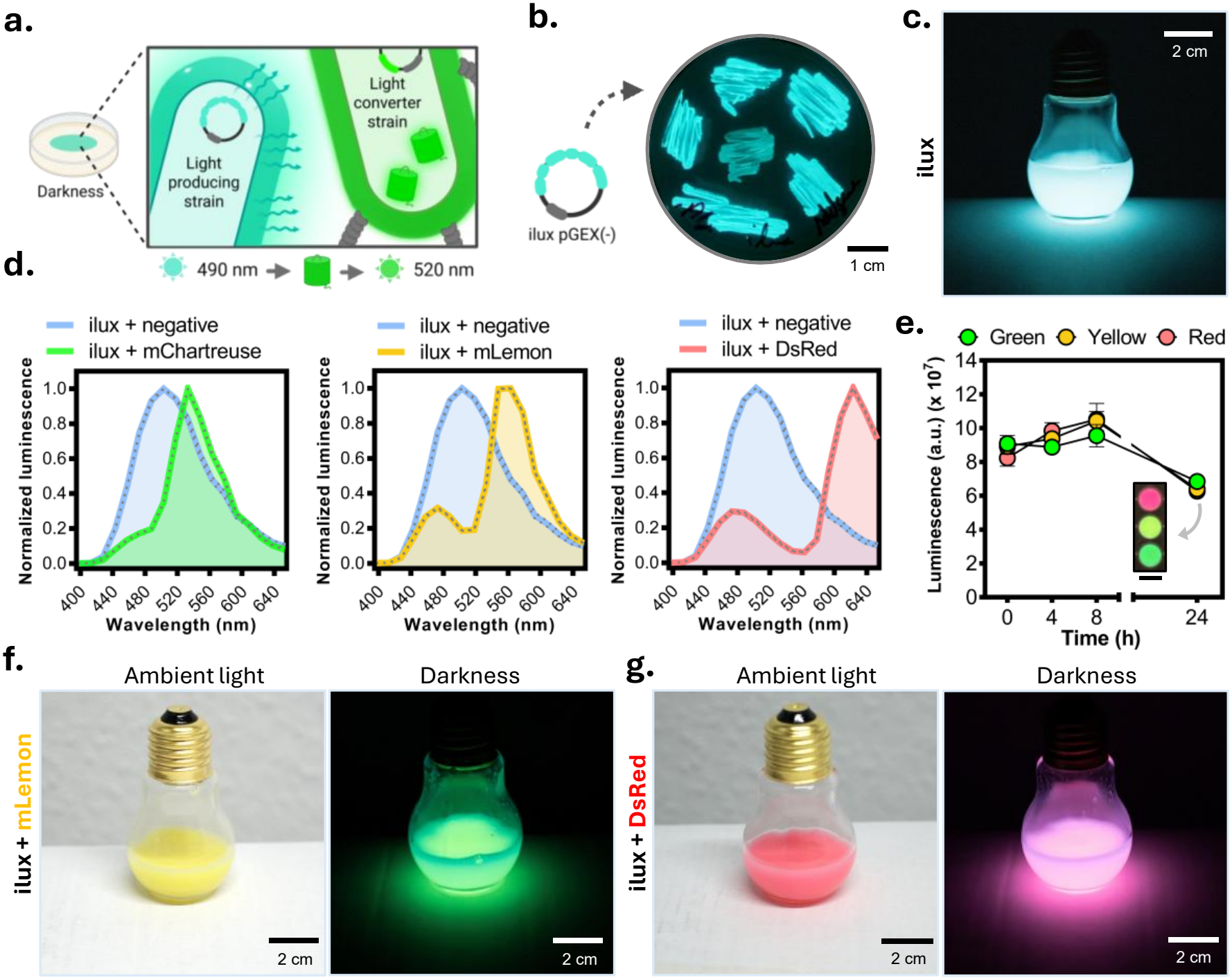
Multicolor autonomous light production with living materials. (**a**) Division-of-labor strategy. Schematic of the generation of fluorescence-emitting living materials (light converter), driven by self-luminescent bacteria. (**b**) Autoluminescence of *E. coli* transformed with the ilux construct. Cyan bioluminescence was captured in the darkness after incubating the ilux strain for two days on YESCA agar at 25 °C (exposure time = 3.4 s). (**c**) Bioluminescence in a light bulb. Image captured in darkness showing the ilux strain in a light bulb (exposure time = 0.8 s). (**d**) Spectral color conversion. Shifts in the luminescence spectra when the ilux bacteria were grown with non-fluorescent bacteria (negative), mChartreuse, mLemon, and DsRed-expressing living materials (ilux + negative: *n* = 2, mean (solid line) ± SD (dotted line), others: *n* = 3, mean (solid line) ± SD (dotted line)). All the values were normalized to the maximum value of each bioluminescence intensity. (**e**) Durability of autonomous light emission over time. The luminescence of the co-cultures of the ilux strain with mChartreuse (green), mLemon (yellow), and DsRed (red) strains, measured at 0, 4, 8, and 24 h after mixing. Measurements were taken following aeration of the samples by resuspending 10 times (*n* = 6, mean ± SD). The inset image corresponds to the light captured at the 24 h timepoint (exposure = 3.4 s, scale bar = 7 mm). (**f**) Yellow light conversion. Images captured under ambient light and in darkness, showing light bulbs containing ilux bacteria mixed with mLemon-expressing living materials (exposure time = 1 s). (**g**) Red light conversion. Images captured under ambient light and in darkness, showing light bulbs containing ilux bacteria mixed with DsRed-expressing living materials (exposure time = 1.3 s).

As the autonomous light source, we engineered a strain expressing the improved version of the lux operon^58^ (ilux), which produces visible cyan bioluminescence (∼490 nm) in an agar plate upon IPTG induction (**Fig. 5b** and **5c**).

Next, we assessed whether the ilux strain, serving as the excitation source, would excite the fluorescent proteins in the living materials when co-cultured together. Luminescence spectra confirmed the spectral conversion relative to the ilux control mixed with non-fluorescent bacteria. Each co-culture showed a redistribution of the emitted light toward the emission wavelength of the corresponding reporter: mChartreuse toward green, mLemon toward yellow, and DsRed toward red (**Fig. 5d**). We further investigated the light conversion efficiency of living materials producing fusions of fluorescent proteins (Fig. S10a). The mScarlet3 fusions to mChartreuse and mLemon showed enhanced conversion of the self-luminescent light into red emission compared to mScarlet3 alone, suggesting that fusion proteins could serve as more efficient converters for autonomous light emission (Fig. S10b).

To assess the durability of the autonomous light emission, we monitored luminescence over 24 h. Green, yellow, and red-light production remained stable through 8 h and declined modestly by 24 h (**Fig. 5e**). Because bacterial bioluminescence requires molecular oxygen, emission was dependent on aeration of the mixture. For example, green light production increased 6- and 11.5X upon aeration at the 8 and 24 h timepoints, respectively, with similar results observed for yellow and red light (Fig. S10c). Aeration restored substantial light even after 24 h, indicating that cells retained the capacity to produce autonomous multicolor light, and that emission could be reactivated on demand.

Finally, we evaluated the scalability of multicolor light production using this DOL strategy. For that, the living materials were grown in agar plates, while the ilux strain was grown in liquid culture. The two populations were combined in light bulb housings, and images were captured under the same conditions. The light bulb containing mLemon-expressing living materials emitted pronounced yellow fluorescence in the dark (**Fig. 5f**). Similarly, the incorporation of DsRed-expressing living materials into a light bulb containing light-producing bacteria resulted in red fluorescence emission (**Fig. 5g**). To further demonstrate the versatility of this strategy, we also used the ilux strain to autonomously illuminate 2-mL tubes containing living materials expressing mChartreuse, mLemon, or DsRed, resulting in green, yellow, and red fluorescence, respectively (Fig. S10d).

Taken together, these results demonstrate how living materials can be engineered as autonomous, sustained light-emitting devices with tunable spectral properties via a DOL strategy. This modular approach separates light production from spectral conversion, reducing the genetic complexity that would otherwise need to be accommodated within a single isogenic population, where ten genes would need to be coordinately expressed.

### Living materials as machine-readable biosensors

Having established strategies to program color in living materials, we next sought to exploit this capability for a functional application: reconceiving the reporter as an information encoder in a machine-readable form that could report the presence of a target analyte. Such an application requires a substrate on which colored living materials can be grown and read out reliably.

We therefore developed a membrane-supported platform in which uninduced bacteria were cultivated on nitrocellulose membranes placed on top of inducer-containing YESCA agar plates (**Fig. 6a**). Following two days of incubation, the living materials grew on the membrane and reproduced a broad color palette (**Fig. 6b**). The color reached its maximum intensity after 3 days of incubation (Fig. S11a). Apart from allowing high-level coloration, the nitrocellulose membranes supported the formation of curli fibers (Fig. S11b) and the easy removal of the grown material from the substrate layer.

**Figure 6.**
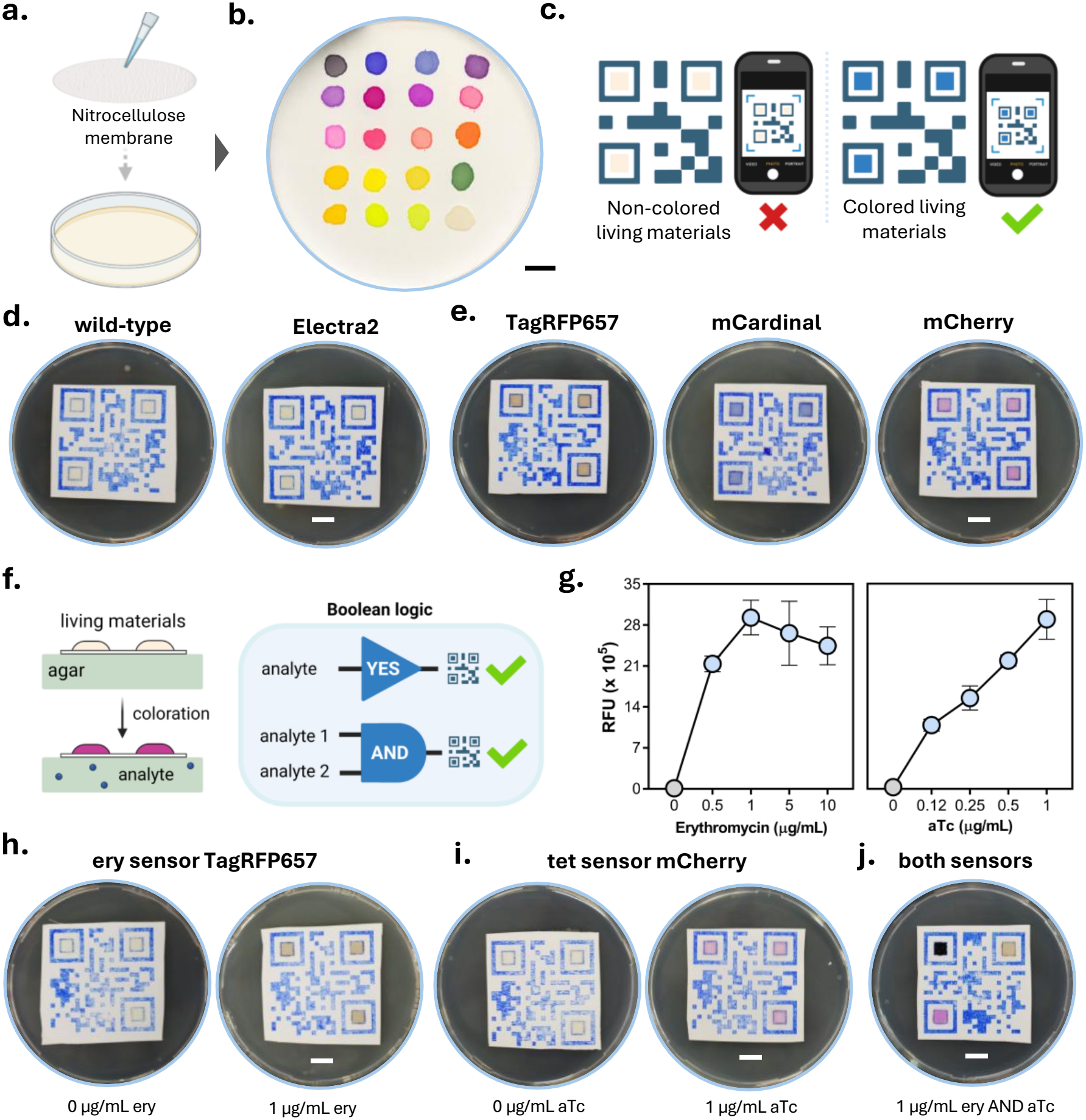
Color-assisted information encoding with living materials. (**a**) Membrane-supported platform. Uninduced bacteria are cultivated onto nitrocellulose membranes placed on top of inducer-containing YESCA agar, allowing the living materials to grow on the membrane. (**b**) Color palette on the membrane. Living materials displaying a range of colors, grown on a nitrocellulose membrane and imaged under ambient light after 3 days. Scale bar = 1 cm. (**c**) Color-assisted QR completion. Illustration showing the concept of color-assisted information encoding. Only colored living materials render the QR code complete and therefore machine-readable. (**d**) Non-colored controls. QR codes whose finder patterns were seeded with non-colored strains (wild-type and Electra2). Scale bar = 1 cm. (**e**) QR completion by colored strains. QR codes whose finder patterns were seeded with colored strains (TagRFP657, mCardinal, and mCherry). The QR code encodes the text ‘Yes’. Scale bar = 1 cm. (**f**) Color-assisted biosensing logic. Scheme of analyte detection on the membrane platform (left) and the implemented genetic logic (right): a YES gate completes the QR code upon detection of a single analyte, and an AND gate upon detection of two analytes. (**g**) Analyte dose-responses. Dose-response of the two biosensors, characterized with a DsRed reporter. Fluorescence (RFU) as a function of ery (left) and aTc (right) concentration, grown at 25 °C (*n* = 4, mean ± SD). (**h**) YES-gate ery biosensing. QR codes produced by the ery sensor in the absence and presence of 1 μg/mL ery. The QR code encodes the text ‘Yes’. Scale bar = 1 cm. (**i**) YES-gate aTc biosensing. QR codes produced by the tet sensor in the absence and presence of 1 μg/mL aTc. The QR code encodes the text ‘Yes’. Scale bar = 1 cm. (**j**) Population-level AND-gate biosensing. QR code with the ery and tet sensors spotted on two separate finder patterns in the presence of 1 μg/mL ery and 1 μg/mL aTc. The QR code encodes the text ‘AND’. Scale bar = 1 cm.

To test whether living materials could complete a machine-readable code, we designed incomplete Quick Response (QR) codes in which the three finder patterns were left blank, rendering the code unreadable (Fig. S12a). We reasoned that bacterial coloration could fill the missing finders and render the code scannable by providing sufficient contrast against the background (**Fig. 6c**). As proof of concept, IPTG-inducible strains were grown within the QR code finder patterns. Both the wild-type and the Electra2-producing strains failed to generate sufficient contrast within the finder patterns, so the code remained incomplete (**Fig. 6d**). In contrast, colored strains producing TagRFP657, mCardinal, or mCherry completed the code after 2 days by filling the finder patterns with a contrasting color (**Fig. 6e**). The completed codes could be read directly from the membrane using a standard smartphone (Fig. S12b).

We next envisioned the use of this encoding platform for biosensing applications by tightly regulating color formation using a genetic switch responsive to target analytes and implementing Boolean logic for the readability of the QR codes (**Fig. 6f**). Toward that end, we replaced the IPTG switch with sensing circuits responsive to analytes of interest to create living material biosensors. Specifically, we constructed two sensor modules, responsive to the antibiotic erythromycin (ery) and anhydrotetracycline (aTc)^59^, a derivative of the antibiotic tetracycline (tet), controlling the expression of the reporter, here functioning as an encoder, and curli fiber formation (Fig. S13a). Both biosensors exhibited minimal leakiness in the absence of analytes, and high dynamic ranges at 1 μg/mL of ery (260X), and 1 μg/mL of aTc (93X) when grown at 25 °C (**Fig. 6g** and Fig. S13b). Increasing the temperature to 30 °C decreased the dynamic ranges but increased the color contrast of the living materials (Fig. S13c). Similar results were obtained when tet sensor detected tet instead of aTc, even though the dynamic range decreased (43X at 25 °C) (Fig. S13d). Furthermore, the induced samples showed visibly higher redness after Congo Red staining, suggesting curli fiber production upon sensing the analytes (Fig. S13e).

Finally, we combined the sensing circuits with the QR code-completion strategy. First, we generated additional sensor strains by replacing the DsRed reporter with TagRFP657 (ery sensor) and mCherry (tet sensor), as these reporters show higher contrast with the white background of the membranes. In these constructs, a single sensor strain fills all the blank finders, so the code behaves as a YES gate, completed only when its analyte is present (**Fig. 6f**). In the absence of analytes, the code remained incomplete, whereas 1 μg/mL ery (**Fig. 6h**) or 1 μg/mL aTc (**Fig. 6i**) led the ery and tet sensor living materials, respectively, to fill the finders with a contrasting color and complete the code. Notably, the tet sensor also completed the code upon detection of tetracycline (Fig. S14a), and rendered it readable directly from the membrane with a smartphone (Fig. S14b). As a final demonstration, we implemented AND logic at the population level by spotting each sensor into one finder, so that completion required both input-gated finders and therefore simultaneous presence of ery and aTc. Neither analyte alone completed the code, whereas ery together with aTc did (**Fig. 6j** and Fig. S15a), and the completed code could again be read directly from the membrane (Fig. S15b and Movie S1). The same analyte-gated completion was obtained when the TagRFP657 reporter in the ery sensor was replaced with mCherry (Fig. S15c, Fig. S15d, and Movie S2).

Collectively, these results demonstrate that living materials can function as machine-readable biosensors, translating the detection of a chemical analyte into a scannable, digitally actionable output.

## Discussion

This study presents MOSAIC, a platform for systematically integrating programmable coloration into curli-based living materials by genetically coupling color expression to material formation (**Fig. 1**). The strategies developed here provide complementary routes to produce color in living materials. Translational fusion yields permanent colors that are genetically fixed within a single strain, requiring no maintenance of a defined population balance (**Fig. 2**), whereas co-culturing yields tunable colors adjustable through the seeding ratio, once growth-rate differences are considered (**Fig. 3**). Together, these strategies provide a highly modular framework for generating living materials with a broad range of colors. Even so, further expansion of the color palette could be readily achieved by incorporating additional fluorescent proteins into the library or generating additional translational fusions and co-cultures.

The use of fluorescent proteins to confer color enabled us to exploit their functional capabilities, whether driven by external illumination or a self-generated light source. First, via translational fusion, we engineered programmable, genetically encoded, visible energy transfer as a functional property of living materials (**Fig. 4**). Second, the DOL strategy involving bioluminescent bacteria allowed the intercellular multicolor light conversion via re-absorption of an autonomous biological light source (**Fig. 5**). Bioluminescent microorganisms have recently emerged as promising components of ELMs, owing to their ability to autonomously generate visible light without external excitation^60–64^. Nevertheless, these studies only report blue/cyan light emission. In parallel, autonomous multicolor bioluminescence has been reported through a Bioluminescence Resonance Energy Transfer (BRET) strategy based on the fusion of a fluorescent protein to a luciferase in bacteria engineered to express the remaining enzymes required for autonomous light production^65,66^. In contrast, the approach presented in this study represents an alternative to achieve multicolor, reactivatable light emission by combining bioluminescent bacteria with colored living materials.

A potential concern regarding fluorescent-protein-based coloration is photostability. Fluorescent proteins have, however, already been established as robust chromophores in real-world photonic devices^67^. They serve as efficient color down-converters in bio-hybrid light-emitting diodes, including devices engineered to retain more than 95% of their brightness over 2,000 hours of operation^68^ and ancestral protein variants that further extend device stability^69^, as well as stable chromophores in luminescent solar concentrators that convert the solar spectrum^68,70^. Living cells have likewise been used directly as color down-converters, with fluorescent-protein-expressing bacteria or spheroplasts embedded in polymer matrices converting the light of an external chip and recoverable by recultivation^23,71^. Such a regenerative capacity is shared by our living materials, which can recover their optical function after photobleaching through continued protein synthesis (Fig. S3).

Finally, we developed a membrane-supported platform that renders the living materials portable and converts their programmable coloration into a machine-readable sensing output (**Fig. 6**). Placing color formation under analyte-responsive switches and arranging the uninduced bacteria within QR codes yielded living materials whose scannability reports a target analyte, decodable by a standard smartphone without specialized instrumentation. Bacterial patterns have previously been used to generate machine-readable codes, including QR codes, but mainly for information encryption and security applications, and typically through photodynamic patterning and intrinsic metabolic responses rather than genetic engineering^72,73^. Here, by contrast, the readout is driven by a genetically encoded, analyte-responsive circuit and gated by population-level logic, making the code a biosensor rather than a fixed information carrier. This approach adds value beyond the naked-eye color change, as it turns a subjective, analog readout into an objective, digitally actionable output. Moreover, this readout requires only minimal, low-cost equipment, as the colorimetric output is visible to the naked eye and the completed code can be captured with a standard smartphone, without the need for sophisticated imaging systems. The readout can additionally be linked to information and perform logical operations at readout, a feature unreachable by visual inspection. In addition, this platform can be readily extended to multiplexed sensing of other analytes, such as heavy metals or organophosphate pesticides, by changing the genetic sensor^74,75^.

Beyond sensing, this membrane platform holds great promise as a versatile, portable canvas for BioArt. In fact, living art involving bacteria is an emerging field that has gained increasing popularity over the past decade^76^. By defining spatial patterns on the membrane and filling them with self-coloring strains, high-resolution multicolor designs can be created, such as Alhambra-inspired mosaics (Fig. S16a) or other artistic designs (Fig. S16b). The visual, creative nature of the platform may also prove valuable as an educational tool in microbial engineering and living materials, complementing existing hands-on biology kits^77^.

The range of functions demonstrated here also speaks to the wider trajectory of ELMs, which are expanding into sectors such as textiles, construction, and biomedicine, built from organisms ranging from bacteria to yeast, microalgae, and fungal mycelium^8,78^. Engineered bacteria, for example, have already been patterned at high resolution onto textiles, ceramics, and plastics^79^. It would therefore be interesting to explore the integration of functional color as an intrinsic property of ELMs based on other microbes.

## Conclusions

This work establishes optical function as a programmable property of ELMs. Rather than treating color as a passive or imaging label, we show that a single self-assembled matrix can be genetically programmed to display, transfer, emit, and read out logic optically. Pairing this optical layer with orthogonal material functions and more complex sensing logic could yield truly multifunctional living materials, with promise for applications such as information-encoding materials and environmental biosensing.

## Experimental Section

### Strains, media, and growing conditions

All the experiments based on living materials were performed using *E. coli* PHL628 (*ΔcsgA*). *E. coli* DH5α was used for cloning purposes. *E. coli* engineered strains were inoculated in Luria-Bertani (LB) medium supplemented with 100 µg/mL of ampicillin and incubated overnight at 37 °C. To grow the living materials, overnight cultures of the engineered bacterial strains were seeded in YESCA agar (per 400 mL: 8 g of agar (Carl Roth), 4 g of casein hydrolysate (Carl Roth), and 0.4 g of yeast extract (Carl Roth)) supplemented with 100 µg/mL of ampicillin and 15 µM of IPTG (all YESCA plates had this composition unless otherwise stated). For the biosensing experiments, different concentrations of erythromycin, tetracycline, and anhydrotetracycline were used instead of IPTG. When living materials were spotted on agar, the overnight cultures were adjusted to an OD_600_ of 2, and 8 µL were spotted on YESCA agar plates prior to incubation for 2 days at 25 °C. When spreading bacteria on agar, 150 µL of the overnight culture was directly spread on YESCA agar plates and incubated for 3 days at 25 °C.

To generate color combinations, overnight cultures of the individual strains were adjusted to the same optical density (OD_600_ = 2) and mixed at the strain combinations and seeding ratios indicated in Fig. 3 and its legend. The mixtures were then spread on YESCA agar and grown as described above.

### Plasmids and gene fragments

The pBbE1a_csgA plasmid^24^, containing the *LacI* repressor and the *csgA* gene, was the backbone used for all IPTG-inducible living materials constructed in this study. The *mScarlet3* coding sequence was amplified from the plasmid *P_tec_*_mScarlet3^80^. The *mCherry* coding sequence was amplified from the plasmid *P_tec_*_mCherry^81^ (Addgene #229145). The ilux pGEX(-) plasmid (Addgene #107879) was used to engineer bioluminescent bacteria^58^. All the plasmids created in this study are listed in Table S1.

Except for mCherry and mScarlet3, all other gene inserts were synthesized as gene fragments by Twist Bioscience (USA). The sequences to build the tetracycline (*tetR* gene and *P_LtetO_* promoter) and erythromycin (*mphR* and *mphA* genes, and *P_mphR_* promoter) were obtained from previous studies^59,82^. The coding sequences of the gene fragments used in this study are listed in Table S2.

### Molecular cloning

DNA oligonucleotides were synthesized by Metabion (Germany). All the primers used in this study are listed in Table S3. For the polymerase chain reaction (PCR), Q5 High Fidelity 2X Master Mix (New England Biolabs (NEB) GmbH, Germany) was used. PCR products were purified using the QIAquick® PCR purification Kit (QIAGEN GmbH, Germany). Compatible DNA fragments were assembled into the plasmid vector via Gibson Assembly^83^ using the NEBuilder® HiFi DNA Assembly kit (NEB, GmbH, Germany). Plasmid extraction was performed using the commercial kit Wizard® Plus SV Minipreps DNA Purification System from Promega (Germany). Plasmids were sequence-verified via Sanger sequencing or whole-plasmid sequencing by Azenta Life Sciences (Germany).

### Protein structure prediction

The structures of the fluorescent protein fusions were predicted using AlphaFold3^54^. Each fusion sequence was provided as input, and the top-ranked model was selected based on the pLDDT and PAE confidence metrics. Predicted structures were inspected for preservation of the canonical β-barrel fold of each fluorescent protein and visualized in Mol*^84^.

### Congo Red assay for curli fiber detection

Living materials spotted on YESCA agar were collected and resuspended in 750 µL of Dulbecco’s Phosphate Buffered Saline (PBS) (Thermo Fisher Scientific) in 1.5 mL Eppendorf tubes. From those, 500 µL was mixed with 500 µL of 0.15 mM Congo Red solution. The mixture was vortexed vigorously and incubated for 2 minutes at room temperature. Following that, tubes were spun down for 10 minutes at 20,000 x g. Bacterial pellets were imaged with a smartphone (iPhone 15). For quantification, 100 µL of the supernatant was transferred into a black-walled, clear bottom 96-well plate (Greiner Bio-One), and the absorbance at 490 nm was measured using the microplate reader (Spark® Multimode, TECAN). The remaining 250 µL of the initial bacterial resuspension was diluted 10x and used to take OD_600_ measurements.

### Rheological measurements of the living materials

The storage modulus (*G′*) of the living materials was characterized by small-amplitude oscillatory shear (SAOS) rheology using an MCR 302e rheometer (Anton Paar, Austria) equipped with a parallel-plate geometry (PP08/S and P-PTD200, Anton Paar). Data were acquired using RheoCompass software v1.32. To characterize the living materials under native conditions, 200 μL of overnight cultures were introduced in plate inserts (VWR, USA; European cat. no. 734-2731) until fully dry. After that, the plate inserts were placed on top of YESCA agar plates and incubated for 3 days at 25 °C. For the measurements, the plate inserts were secured to the rheometer’s bottom plate using double-sided adhesive films, and 300 μL of PBS was added to each insert to minimize dehydration during measurements. Measurements were performed at 25 °C, with *G′* determined at a frequency of 1 Hz, a strain of 0.03%, and a normal force of 10 mN. These parameters were selected based on preliminary amplitude and frequency sweep experiments, as well as previously reported rheological characterization of related curli-based living materials^31,85^. For each sample, ten consecutive measurements were recorded and averaged to obtain the reported *G′* value. Three independently prepared samples were grown and characterized separately.

### Characterization of the living materials thickness

The protocol was adapted from a previously described study^85^. Living materials spotted on YESCA agar were directly imaged using the Ganymede GAN312 OCT (Thorlabs Ganymede, USA) equipped with an 880 nm central wavelength beam and a Thorlabs LSM03 scanning objective. Cross-sectional images were acquired using the software ThorImage OCT 5.6 with the following parameters: an A- and B-scan averaging of 5, a Hann Apodization window, and an image frequency of 40 kHz. An image length of 7.5 mm was captured. The thickness was determined by dividing the area of the living material by its length. For thickness calculations, the refractive index was set to 1.4^85^. Three independently prepared samples were grown and measured separately.

The area of the OCT cross-sectional images was determined in Fiji^86^ (ImageJ 1.53k) using the BioVoxxel Toolbox^87^ and a custom macro. Images were converted to 8-bit grayscale, filtered using a median filter (radius = 10 pixels), background-corrected using the Convoluted Background Subtraction tool (rolling radius = 250 pixels), and contrast-enhanced (saturated = 0.01% normalize). The living material was segmented by automatic thresholding using the Li algorithm. Binary masks were refined by morphological closing (35 iterations) followed by erosion (5 iterations). A rectangular region containing the living material was manually selected to exclude lateral background regions before analysis. Objects were detected using the Analyze Particles function, and the area of the ROIs was measured automatically.

### Photobleaching and self-regeneration assay

Living materials spotted on YESCA agar and expressing mChartreuse were split into four treatment groups: untreated, photobleached, heat-inactivated (heated), and photobleached + heated. Heat inactivation was performed by incubating the samples at 60 °C for 90 minutes. The samples consisted of 5 μL of bacteria (OD_600_ = 3) deposited in a black-walled, clear bottom 384-well plate (Greiner Bio-One). To create a single layer of cells in the wells, the plate was centrifuged for 10 minutes at 300 x g before photobleaching. Photobleaching was performed on an inverted ZEISS LSM 880 laser-scanning confocal microscope equipped with a Plan-Apochromat 20×/0.8 objective (Zeiss, Oberkochen, Germany). mChartreuse fluorescence was photobleached using 488-nm argon and 405-nm lasers at maximum power with a pixel dwell time of 231 μs. Whole-well photobleaching was achieved by sequentially repositioning the photobleaching region across the well. After treatment, 5 μL of each condition was transferred to a black-walled, clear bottom 96-well plate, and 95 μL of LB (100 µg/mL of ampicillin without IPTG) was added to each well. Partial recovery of the optical function was assessed by measuring fluorescence intensity (mChartreuse), and growth was monitored through the absorbance at 600 nm over time under shaking conditions at 37 °C. Fluorescence was recorded with the following settings. Z-position = 18000, excitation = 485 nm, emission = 530 nm, gain = 45. After the kinetics, the uninduced, non-heated bacteria were spotted on YESCA agar (100 µg/mL ampicillin and 15 µM IPTG) and incubated for 3 days at 25 °C. Finally, living materials were imaged with a smartphone (iPhone 15) to capture the color recovery. Three independent living materials were included per condition.

### Confocal fluorescence microscopy

Samples were imaged using an inverted Zeiss LSM 880 laser-scanning confocal microscope equipped with a Plan-Apochromat 63×/1.4 objective. For multicolor imaging, co-culture samples were used to establish sequential acquisition settings and ensure complete spectral separation of the fluorescent signals, thereby preventing fluorescence bleed-through between detection channels. Images covering an area of 33.74 × 33.74 μm (476 × 476 pixels) in the XY plane were acquired using ZEN 2.3 SP1 Black Edition software (Zeiss).

### Living materials fluorescence imaging

To visualize the relative composition of the two strains within the living materials, 2 μL droplets of uninduced bacteria were spotted onto YESCA agar and grown for 2 or 3 days (indicated in each experiment) at 25 °C. The spotted living materials were then imaged directly on the agar plate using the microscope ZEISS Axiovert 5. mChartreuse was imaged on the GFP channel (470 nm excitation, exposure time = 0.6 ms) and TagRFP657 on the Cy5 channel (625 nm excitation, exposure time = 17 ms). Acquisition settings were kept identical across all conditions. Fluorescence images were processed in Fiji^86^. The channels were colored (green and magenta, respectively) and merged, and the images were cropped to the frontier region of each living material for display. Brightness and contrast adjustments were applied identically across all images and conditions. Three independent living materials were imaged per seeding condition.

### Flow cytometry

Living materials grown at different ratios were resuspended in PBS and dispersed properly by vortexing before analysis. Samples were run on an Attune NxT Acoustic Focusing Cytometer (Thermo Fisher Scientific) equipped with blue (488 nm) and red (638 nm) lasers. mChartreuse was detected on the BL1 channel (488 nm excitation, 530/30 nm emission) and TagRFP657 on the RL1 channel (638 nm excitation, 670/14 nm emission). Detector voltages were set to 320 (FSC), 400 (SSC), 400 (BL1), and 400 (RL1), and samples were acquired at a flow rate of 25 µL/min. Events were first gated on forward and side scatter (FSC/SSC). Doublets were then excluded by height-vs-width gating, and the resulting single-cell population was separated into TagRFP657-positive (red) and mChartreuse-positive (green) subsets. Data were analyzed using FlowJo/Attune software. The final population ratio was calculated as the ratio of TagRFP657-positive to mChartreuse-positive events.

### Color quantification and CIELAB analysis

Living materials were photographed under the same lighting conditions against the same white/grey background with a smartphone (iPhone 15). For each sample, a region of interest was drawn over a representative, uniformly colored area (Fig. S8c), and the mean red, green, and blue (RGB) intensities were measured using Fiji^86^ (Table S4). RGB values were then converted to CIELAB (L*, a*, b*) coordinates using the standard sRGB-to-CIELAB transformation (D65 reference white) (Table S4)^88^. The chroma (C*) was calculated from the a* and b* coordinates as C* = √(a*² + b*²).

### FRET and fluorescence emission measurements

Spotted living materials were imaged using a smartphone (iPhone 15) under violet (405 nm) or blue light illumination (460 nm). After imaging, the living materials were resuspended and diluted in PBS, and 100 μL of each sample was added to a black-walled clear bottom 96-well plate for microplate reader measurements. OD_600_ was measured, and samples were diluted to a comparable optical density (OD_600_ of 0.1-0.15) across all conditions to normalize for cell density. Emission spectra of mJuniper, mLemon, and the fusion were recorded with: Z-position = 16400, excitation = 405 nm, emission = 450 to 600 nm, wavelength interval = 2 nm, gain = 40. Direct acceptor excitation (mLemon) was measured with: Z-position = 16400, excitation = 500 nm, emission = 540 nm, gain = 50. After subtracting the background (signal of non-fluorescent bacteria), the FRET ratio was calculated as the acceptor emission peak (528 nm) divided by the donor emission peak (482 nm). Measurements were performed in triplicate.

### Multicolor bioluminescence measurement

Overnight cultures of the living materials-encoding bacteria and the self-luminescent bacteria were mixed in a 1:1 ratio and spread in small (6 cm) YESCA agar plates and incubated at 25 °C for 2 days. After that, the bacteria were collected with a spatula and resuspended in 1 mL of PBS. 100 µL were transferred into a white 96-well plate (Greiner Bio-One). The luminescence scan was quantified using the microplate reader with the following parameters: starting wavelength = 398 nm, ending wavelength = 653 nm, wavelength interval = 15 nm, integration time (ms) = 1000. The samples were pipetted exactly 10 times before taking the measurements. For the light durability experiment, this was repeated at time 0, 4, 8 and 24 h. The image at 24 h timepoint was taken with a smartphone under dark conditions (exposure time = 3.4 s).

### Multicolor bioluminescence imaging

100 μL of an ilux-carrying overnight culture was sub-cultured in 125 mL of LB supplemented with 100 µg/mL ampicillin and incubated for 2-3 hours at 37 °C. After that, the inducer (20 µM IPTG) was added, and induction was performed at 25 °C for 16 hours. The next day, the bioluminescent cells were concentrated in 25 mL of LB, and this mixture was used to resuspend the living materials grown in 4 YESCA agar plates (9 cm), which were collected with a spatula. The final mixture was transferred into light bulb-shaped containers or in 2-mL Eppendorf tubes, and images were captured with a SONY camera (model ILCE-7M4) under both ambient light and darkness. All the images taken in the darkness were captured with a 50 mm lens, f/2.8, ISO 12800, and no flash. The exposure times are indicated in the figure captions.

### Quantification of the biosensor dynamic range

Overnight cultures of the living tet and ery biosensors were spotted on YESCA agar supplemented with 100 µg/mL ampicillin and a defined concentration of erythromycin, aTc, or tetracycline (indicated in the figure captions) and grown for 2 days at either 25 or 30 °C. After growth, the living biosensors were resuspended and diluted in PBS, and 100 μL of each sample was added to a black-walled, clear bottom 96-well plate for microplate reader measurements. DsRed fluorescence was detected with: Z-position = 16400, excitation = 550 nm, emission = 590 nm, gain = 80. OD_600_ was measured across all conditions to normalize for cell density. The dynamic range of each biosensor was calculated as the ratio of the background-subtracted (non-fluorescent bacteria), OD_600_-normalized fluorescence in the presence of the inducer to that of the uninduced control. Measurements were performed in quadruplicate.

### Membrane-supported growth of living materials for biosensing and artistic patterning

White nitrocellulose membranes (0.45 Micron, 30 cm x 3.5 m roll, Thermo Scientific) were used as a canvas for self-coloring living materials. The patterned membranes were first stamped with blue ink using either a QR code stamp (Fig. S12a) (manufactured at INM’s workshop) or a wooden stamp containing the design. Membranes were sterilized by exposure to UV light (254 nm) for 30 minutes and placed on top of YESCA agar plates. For the artistic designs, overnight uninduced cultures were used as biopaint, which developed the color following incubation at 25 °C for up to 3 days. For the biosensors, overnight uninduced cultures were spotted onto the finder patterns of the QR code membranes, placed on YESCA agar supplemented with 100 µg/mL ampicillin and, when indicated, 1 µg/mL erythromycin and/or 1 µg/mL aTc, and grown for 2 days at 30 °C. Images were captured with a digital camera (Canon EOS R50) against a black background. QR codes were generated using QR.io as static codes encoding the text strings “Yes” and “AND”. Correct decoding was verified by scanning the completed codes directly from the membranes with multiple standard smartphone QR scanners. The scanning screenshots and videos shown were acquired with an iPhone 15.

### Statistical analysis

Data are presented as the mean ± standard deviation (SD) of *n* independent biological replicates, with *n* indicated in each figure legend. Statistical analyses were performed using GraphPad Prism 7.0 software. For comparisons of multiple groups against a common control, one-way ANOVA followed by Dunnett’s multiple-comparisons test was used. For comparisons among multiple groups (all pairwise), one-way ANOVA followed by Tukey’s multiple-comparisons test was used. Statistical significance is denoted as: ns (not significant), * (*p* <0.05), ** (*p* <0.01), *** (*p* <0.001), and **** (*p* <0.0001).

## Data availability

Data supporting the findings of this study are available from the corresponding author upon request.

## Acknowledgements

We thank Dr. Shrikrishnan Sankaran for providing the *P_tec_*_mCherry and *P_tec_*_mScarlet3 plasmids, and Prof. Dr. Stefan W. Hell for kindly granting permission to use the ilux pGEX(-) plasmid. We thank Lars Knaack for his assistance with image acquisition. We are deeply thankful to Domenico Bertucci, Christian Ehrsfeld, and the whole INM workshop for manufacturing the QR-code stamps. Schematic illustrations were created with BioRender.com. During the preparation of this manuscript, the authors used artificial intelligence to assist with language editing and text refinement. The authors reviewed, verified, and edited the content, and take full responsibility for it.

## Author contributions

M.B.-A. and W.W. conceived the study. M.B.-A. designed and performed all the cloning and most of the experiments, and analyzed the corresponding data. G.M.-G. performed the OCT and rheological measurements and analyzed the corresponding data. C.N.D. performed the confocal microscopy and photobleaching experiments. B.M. generated the artistic designs. M.B.-A. prepared the figures and wrote the manuscript with input from all authors. W.W. supervised the project and acquired funding. All authors revised and commented on the manuscript.

## Supporting Information

Supporting Information is available online.

