## Supplementary Information for "Programmable Color and Optical Function in Engineered Living Materials"

* e-mail: wilfried.weber@leibniz-inm.de

**Table S1**: Plasmids generated in this study.

| PLASMID ID | SYSTEMATIC NAME | ENCODED GENES |
| --- | --- | --- |
| **pMBA001** | *P_csgA_mLemon* | *ampR, lacI, csgA, mLemon* |
| **pMBA002** | *P_csgA_mCherry* | *ampR, lacI, csgA, mCherry* |
| **pMBA003** | *P_csgA_mScarlet3* | *ampR, lacI, csgA, mScarlet3* |
| **pMBA005** | *P_csgA_mJuniper* | *ampR, lacI, csgA, mJuniper* |
| **pMBA006** | *P_csgA_mChartreuse* | *ampR, lacI, csgA, mChartreuse* |
| **pMBA007** | *P_csgA_mRFP1* | *ampR, lacI, csgA, mRFP1* |
| **pMBA008** | *P_csgA_Electra2* | *ampR, lacI, csgA, Electra2* |
| **pMBA009** | *P_csgA_mCardinal* | *ampR, lacI, csgA, mCardinal* |
| **pMBA010** | *P_csgA_mTurquoise2* | *ampR, lacI, csgA, mTurquoise2* |
| **pMBA011** | *P_csgA_TagRFP657* | *ampR, lacI, csgA, TagRFP657* |
| **pMBA014** | *P_csgA_PSmOrange* | *ampR, lacI, csgA, PSmOrange* |
| **pMBA015** | *P_mLemon* | *ampR, lacI, mLemon* |
| **pMBA016** | *P_csgA_mCar:mSc* | *ampR, lacI, csgA, mCardinal:mScarlet3* |
| **pMBA017** | *P_csgA_mCar:mCha* | *ampR, lacI, csgA, mCardinal:mChartreuse* |
| **pMBA018** | *P_csgA_mLe:mSc* | *ampR, lacI, csgA, mLemon:mScarlet3* |
| **pMBA019** | *P_csgA_mJun:mLe* | *ampR, lacI, csgA, mJuniper:mScarlet3* |
| **pMBA020** | *P_csgA_mLe:Cher* | *ampR, lacI, csgA, mLemon:mCherry* |
| **pMBA021** | *P_csgA_mLe:mCar* | *ampR, lacI, csgA, mLemon:mCardinal* |
| **pMBA022** | *P_csgA_mCha:mSc* | *ampR, lacI, csgA, mChartreuse:mScarlet3* |
| **pMBA023** | *P_csgA_mCar:mSc:mCha* | *ampR, lacI, csgA, mCardinal:mScarlet3:mChartreuse* |
| **pMBA024** | *P_csgA_mJun:mLe* | *ampR, lacI, csgA, mJuniper:mLemon* |
| **pMBA025** | *P_csgA_mCar:mOra* | *ampR, lacI, csgA, mCardinal:PSmOrange* |
| **pMBA047** | *P_csgA_El:mCha* | *ampR, lacI, csgA, Electra2:mChartreuse* |
| **pMBA048** | *P_csgA_DsRed* | *ampR, lacI, csgA, DsRed* |
| **pMBA061** | *P_csgA_miRFP670nano3* | *ampR, lacI, csgA, miRFP670nano3* |
| **pMBA066** | *P_mphR_csgA_DsRed* | *ampR, mphR, mphA, csgA, DsRed* |
| **pMBA067** | *P_tetR_csgA_DsRed* | *ampR, tetR, csgA, DsRed* |
| **pMBA068** | *P_mphR_csgA_TagRFP657* | *ampR, mphR, mphA, csgA, TagRFP657* |
| **pMBA069** | *P_mphR_csgA_mCherry* | *ampR, mphR, mphA, csgA, mCherry* |
| **pMBA070** | *P_tetR_csgA_mCherry* | *ampR, tetR, csgA, mCherry* |

**Table S2:** DNA sequences of protein coding sequences used in this study.

| GENE | DNA SEQUENCE (5’ – 3’) |
| --- | --- |
| ***mLemon*** | ATGAGCAAAGGCGAAGAACTGTTCACCGGCGTGGTGCCGATTCTGGTGGAACTGGATGGCGATGTGAAC<br>GGCCATAAGTTTAGCGTGCGCGGCGAAGGCGAAGGCGATGCGACCATTGGCAAACTGACCCTGAAATTC<br>ATTTGCACCACCGGCAAACTGCCGGTGCCGTGGCCGACCCTGGTGACCAGCCTGGGCTATGGCGTGCA<br>GTGCTTTGCGCGCTATCCGGATCATATGAAACAGCATGATTTTTTTAAAAGTGCGATGCCGGAAGGCTATG<br>TGCAGGAACGCACCATTAGCTTTAAAGATGATGGCACCTATAAGACCCGCGCGGAAGTGAAGTTTGAAGG<br>CGATACCCTGGTGAACCGCATTGAACTGAAAGGCAGCGGCTTTAAAGAAGATGGCAACATTCTGGGCCAT<br>AAACTGGAATATAACTATAACAGCCATAAAGTGTATATTACCGCGGATAAACAGAAAAACGGCATTAAAGCGA<br>ACTTTAAAATTCGCCATAACGTGGAAGATGGCAGCGTGCAGCTGGCGGATCATTATCAGCAGAACACCCC<br>GATTGGCGATGGCCCGGTGCTGCTGCCGGATAACCATTATCTGAGCTATCAGAGCAAACTGAGCAAAGAT<br>CCGAACGAAAAACGCGATCATATGGTGCTGCTGGAATTTCTGACCGCGGCGGGCATTACCCATGGCATGG<br>ATGAACTGTACAAATAA |
| ***mJuniper*** | ATGTCGAAAGGAGAAGAGCTGTTTACCGGGGTAGTTCCGATTCTTGTGGAATTGGATGGCGACGTGAATG<br>GTCATAAATTTAGTGTTCGCGGAGAAGGCGAAGGGGATGCCACTATCGGCAAACTGACCCTGAAATTCAT<br>CTGCACCACCGGTAAACTGCCGGTGCCGTGGCCGACCCTGGTGACCACGCTGACCTGGGGGGTACAAT<br>GTTTTGCACGCTACCCGGATCATATGAAACAACACGATTTTTTTAAGAGCGCAATGCCTGAGGGCTACGTG<br>CAGGAACGTACCATTAGCTTTAAAGATGATGGCACCTATAAAACGCGCGCCGAAGTTAAATTTGAGGGCGA<br>TACCTTAGTCAACCGTATCGAGTTAAAGGGTAGTGGGTTTAAGGAAGATGGCAACATTCTGGGTCATAAAC<br>TGGAATATAATTACTTCAGTGATAAAGTTTACATTACGGCTGATAAACAGAAAAATGGCATTAAAGCGAACTT<br>TAAAATTCGTCACAACGTTGAGGATGGCAGCGTTCAACTGGCCGATCATTATCAGCAGAACACTCCGATTG<br>GTGACGGACCGGTACTGCTGCCCGACAACCACTACTTATCAACGCAGAGCAAACTGTCAAAAGATCCTAA<br>CGAGAAGCGTGACCATATGGTACTGCTGGAATTTGTAACTGCGGCGGGCATTACCCACGGAATGGATGAA<br>TTATACAAATAA |
| ***mTurquoise2*** | ATGGTGTCCAAAGGCGAGGAATTGTTTACAGGTGTGGTTCCCATTCTGGTCGAACTGGACGGAGATGTTA<br>ATGGGCATAAATTTAGCGTTAGTGGCGAGGGCGAAGGAGATGCAACGTACGGTAAATTAACCCTGAAATTT<br>ATCTGTACCACGGGCAAGTTGCCCGTGCCGTGGCCGACGCTTGTCACTACCCTTTCATGGGGGGTTCAG<br>TGCTTTGCACGCTATCCGGATCACATGAAACAGCATGATTTTTTTAAAAGCGCGATGCCGGAGGGTTACGT<br>CCAAGAGCGCACCATTTTTTTCAAGGATGATGGCAATTATAAAACTCGCGCAGAGGTAAAATTTGAAGGCG<br>ATACCCTGGTTAATCGCATCGAGTTAAAAGGTATTGATTTTAAAGAAGATGGTAATATCTTAGGCCACAAACT<br>GGAATACAATTACTTTAGCGATAATGTCTATATCACCGCGGATAAACAGAAAAACGGGATTAAAGCGAACTT<br>CAAGATCCGCCATAATATTGAAGATGGCGGGGTGCAGTTGGCGGATCATTATCAGCAGAACACCCCAATTG<br>GCGATGGCCCCGTACTTCTGCCGGACAACCACTATTTATCAACCCAGTCTAAGTTATCGAAAGATCCTAAC<br>GAAAAGCGCGATCACATGGTATTACTGGAGTTTGTTACCGCCGCGGGTATCACGCTGGGTATGGACGAGC<br>TGTATAAA |
| ***mChartreuse*** | ATGAGCAAAGGCGAAGAACTGTTTACTGGTGTAGTTCCGATTTTGGTGGAATTAGATGGCGATGTTAATGG<br>CCACAAGTTTAGCGTACGTGGCGAAGGCGAAGGCGATGCCACAATCGGCAAATTAACCCTGAAATTCATC<br>TGCACCACGGGCAAACTGCCAGTGCCTTGGCCTACGTTAGTTACTACCCTGACGTATGGCGTCCAGTGCT<br>TCAGTCGTTATCCCGACCATATGAAACAACATGATTTCTTTAAGAGCGCGATGCCGGAAGGCTATGTTCAG<br>GAGCGCACCATCAGCTTTAAGGACGATGGGACCTATAAAACTCGTGCGGAGGTGAAATTTGAAGGGGACA<br>CCCTGGTGAACCGTATCGAGTTAAAAGGCAGCGGTTTTAAAGAGGATGGTAACATCTTGGGCCATAAACTT<br>GAATATAACTATAATTCTCATAAGGTGTATATTACCGCAGATAAACAGAAAAACGGGATTAAAGCGAACTTCA<br>AAATTCGCCATAATGTAGAGGATGGTAGCGTGCAGTTAGCCGATCATTATCAGCAAAACACTCCGATTGGT<br>GATGGGCCTGTTTTACTGCCGGACAACCATTACCTGTCAACACAGAGTAAACTGAGTAAGGACCCAAATGA<br>AAAGCGCGACCACATGGTCCTTTTAGAGTTCGTGACTGCGGCGGGGATTACACATGGCATGGATGAATTG<br>TACAAATAA |
| ***mCardinal*** | ATGGTGTCAAAGGGGGAAGAGCTTATTAAGGAAAATATGCACATGAAATTGTACATGGAAGGTACAGTTAAT<br>AACCATCATTTCAAATGCACCACCGAGGGGGAAGGCAAGCCGTATGAGGGGACTCAGACTCAGCGTATTA<br>AGGTGGTTGAAGGAGGCCCGCTGCCGTTCGCGTTCGACATCCTTGCCACCTGTTTTATGTACGGCTCGAA<br>AACCTTCATTAACCACACCCAAGGCATTCCGGATTTCTTCAAACAGAGTTTCCCTGAAGGCTTCACTTGGG<br>AACGCGTGACGACCTATGAAGATGGTGGTGTCCTGACCGTGACTCAGGACACCTCTCTGCAAGATGGGT<br>GTTTGATTTATAACGTGAAACTGCGTGGTGTGAACTTCCCCAGTAACGGCCCAGTTATGCAGAAGAAAACG<br>CTGGGCTGGGAGGCCACCACTGAAACGTTGTACCCGGCTGATGGTGGACTGGAAGGTCGTTGTGATATG<br>GCGCTGAAGTTGGTTGGTGGCGGGCATCTGCATTGCAATCTGAAAACTACCTATCGTTCTAAGAAACCAG<br>CGAAAAATCTGAAAATGCCGGGCGTGTACTTTGTAGATCGCCGCTTGGAACGCATTAAAGAGGCGGACAA<br>TGAAACATACGTCGAACAGCATGAGGTGGCCGTGGCCCGCTATTGTGACCTTCCGAGCAAACTGGGCCA<br>CAAACTGAACGGGATGGATGAACTGTACAAA |
| ***Electra2*** | ATGGTTAGCAAGGGTGAGGAACTGATCGAAGAGAACATGCGCATGAAGGTGGTAATGGAGGGGAGTGTG<br>AACGGTCACCAATTTAAATGTACGGGTGAGGGAGAAGGCCGCCCTTATGAAGGCGTTCAGACGATGCGCA<br>TCAAAGTTATCGAAGGCGGACCGCTTCCTTTCGCATTTGATATCTTAGCCACGAGCTTCCTGTTCGGTAGT<br>AAGACGTTTATTAAGTACCCTGCGGATATCCCGGATTTCTTTGAGCAGTCATTCCCAGAAGGCTTCACGTG<br>GGAGCGCGTTACGCGCTATGAGGACGGGGGAGTTGTAACAGTCACCCAAGATACGAGCTTGGAAGACGG<br>CGGCCTGGTCTACAATGTGAAGGTACGCGGAGTCAACTTTCATAGTAAGGGCCCGGTCATGCAGAAGAAA<br>ACCGAAGGTTGGGAACCGTTTACGGAAATGATGTACCCGGCGGATGGCGGCCTGCGTGGCTACACCGAT<br>ATTGCACTGAAAGTAGATGGTGGTGGCCATCTGCACGCAAATATTGTGACCACCTACCGTAGCAAAAAAAC<br>CGTCGGAAACATTAAAATGCCGGGCGTTCATGCGGTAGATTATCGTCTGGAACGCATTGAGGAAAGCGATA<br>ATGAAACATACGTGGTGTTACGTGAAGTAGCCGTCGCCAAATACTCTAATCTGGGCGGTGGTATGGATGAA<br>CTGTTCAAATAA |

| | |
|---|---|
| ***mRFP1*** | ATGGCGAGCAGCGAAGACGTGATTAAGGAGTTTATGCGTTTCAAAGTTCGCATGGAAGGAAGTGTCAACG<br>GGCATGAATTCGAGATTGAAGGAGAAGGTGAAGGCCGTCCATACGAAGGTACCCAGACGGCGAAACTTAA<br>GGTGACGAAAGGTGGCCCGCTGCCGTTTGCGTGGGACATCCTGTCCCCTCAGTTCCAGTATGGTTCTAA<br>GGCCTACGTAAAGCATCCGGCTGATATTCCTGATTATCTTAAATTGAGCTTCCCTGAGGGTTTTAAGTGGGA<br>GCGTGTAATGAATTTCGAAGATGGGGGTGTGGTGACCGTGACCCAGGATTCTTCACTGCAGGATGGCGA<br>ATTTATCTATAAAGTCAAACTGCGTGGTACCAATTTCCCGTCTGATGGTCCGGTAATGCAGAAAAAAACAAT<br>GGGTTGGGAAGCCAGCACCGAACGCATGTACCCGGAAGATGGAGCACTGAAAGGTGAAATTAAAATGCG<br>CCTGAAGTTGAAAGACGGCGGTCACTACGATGCGGAGGTTAAGACGACGTACATGGCGAAAAAACCGGT<br>GCAACTGCCGGGAGCGTATAAAACGGACATTAAACTGGATATTACAAGCCATAACGAGGATTACACCATTG<br>TGGAACAATACGAACGCGCCGAAGGCCGCCATAGCACCGGAGCGTAA |
| ***PSmOrange*** | ATGGTCAGTAAAGGCGAGGAGAATAACATGGCGATTATCAAAGAATTCATGCGTTTTAAGGTGCGTATGGA<br>AGGCACTGTGAACGGTCACGAATTCGAAATCGAAGGTGAAGGCGAAGGCCGTCCGTACGAAGGCTTTCA<br>GACGGCCAAATTGAAAGTAACGAAAGGAGGTCCGCTTCCGTTTGCGTGGGATATTTTATCGCCACTGTTCA<br>CCTATGGCTCTAAAGCATACGTCAAACACCCGGCAGACATTCCGGACTACTTTAAGTTAAGCTTTCCGGAG<br>GGGTTTAAGTGGGAACGTGTGATGAACTACGAAGATGGCGGCGTGGTGACCGTCACCCAGGATTCATCG<br>CTGCAGGATGGCGAATTCATCTACAAAGTTAAGATGCGTGGTACGAATTTCCCTAGCGATGGGCCGGTCAT<br>GCAGAAAAAAACTATGGGTTGGGAGGCGTCTAGTGAGCGTATGTACCCGGAAGACGGGGCGCTGAAAGG<br>TGAAATCCGCATGCGCCTGAAGTTAAAGGACGGTGGTCATTATACCAGCGAGGTCAAAACTACGTACAAA<br>GCGAAAAAGAGCGTTCAGTTACCTGGTGCGTATATTGTAGGAATTAAATTAGATATTACGAGCCACAACGAA<br>GACTATACTATTGTTGAGCAGTACGAACGTGCGGAGGGCCGCCATTCGACCGGCGGCATGGATGAGCTG<br>TATAAATAA |
| ***TagRFP657*** | ATGTCAGAACTGATTACGGAAAACATGCACATGAAACTGTATATGGAAGGCACAGTTAATAACCACCATTTC<br>AAATGCACATCGGAAGGTGAAGGAAAACCGTATGAAGGGACACAGACCCAGCGTATTAAAGTGGTGGAAG<br>GCGGCCCACTGCCATTCGCTTTTGATATTTTAGCGACCTCTTTCATGTATGGAAGTCATACTTTCATTAACC<br>ATACGCAGGGTATCCCGGACTTTTGGAAACAATCCTTTCCGGAAGGCTTCACTTGGGAACGTGTCACCAC<br>GTACGAAGACGGTGGTGTGTTGACCGCAACCCAGGATACCTCGCTTCAAGATGGCTGCCTGATCTATAAC<br>GTGAAAATTCGCGGTGTGAATTTTCCGAGTAACGGCCCAGTGATGCAGAAAAAAACCCTGGGCTGGGAA<br>GCGCACACCGAAATGCTGTATCCTGCTGATGGTGGCTTGGAAGGTCGCACGGCGCTTGCGCTTAAATTG<br>GTCGGTGGCGGTCATCTGATTTGTAATTTTAAAACCACTTATCGCAGCAAGAAACCGGCCAAGAATCTGAA<br>AATGCCGGGCGTATATTATGTGGATTATCGTTTGGAACGCATCAAAGAAGCTGACAAAGAAACCTACGTTG<br>AACAACATGAGGTCGCAGTAGCTCGCTACTGTGACCTGCCCTCTAAGCTGGGCCACAAACTTAATTAA |
| ***DsRed*** | ATGCGTAGCAGCAAAAACGTGATTAAAGAATTTATGCGTTTTAAAGTCCGCATGGAAGGCACCGTGAACGG<br>CCATGAATTTGAAATTGAAGGTGAGGGCGAAGGCCGTCCTTATGAAGGTCATAACACGGTCAAACTTAAAG<br>TCACAAAAGGCGGTCCACTGCCGTTCGCATGGGACATTTTATCACCGCAGTTCCAGTACGGTTCCAAAGT<br>ATATGTCAAACATCCAGCAGATATCCCTGACTATAAGAAACTGTCGTTCCCGGAAGGATTCAAATGGGAGC<br>GTGTTATGAATTTTGAAGATGGCGGGGTGGTTACGGTGACTCAGGATAGCTCTCTGCAGGATGGCTGTTTT<br>ATCTATAAAGTCAAGTTTATCGGTGTTAATTTTCCGTCAGATGGTCCGGTGATGCAGAAGAAGACTATGGGA<br>TGGGAAGCATCCACCGAACGCTTATACCCGCGCGACGGCGTACTGAAAGGTGAAATCCATAAAGCGTTGA<br>AACTGAAAGACGGCGGACACTACCTGGTCGAATTTAAATCCATCTACATGGCAAAAAAACCTGTCCAGCTG<br>CCGGGCTACTACTACGTAGACAGTAAACTTGATATCACCTCTCATAACGAAGATTATACCATTGTGGAACAG<br>TATGAGCGCACAGAGGGTCGTCACCATCTGTTCTTATAA |
| ***miRFP670<br>nano3*** | ATGGCTAACCTGGATAAAATGCTGAACACCACCGTCACCGAAGTGCGCAAATTCCTGCAGGCTGACCGCG<br>TCTGCGTGTTTAAATTTGAAGAAGACTACAGCGGCACGGTTAGCCATGAAGCGGTTGATGACCGTTGGAT<br>CTCCATTCTGAAAACGCAGGTGCAGGACCGCTACTTCATGGAGACCCGCGGTGAAGAGTATGTTCACGG<br>CCGTTACCAGGCGATTGCCGATATTTACACCGCGAACCTGGTTGAGTGCTACCGTGATCTGCTGATTGAGT<br>TCCAGGTGCGTGCGATTCTGGCGGTGCCGATTCTGCAGGGCAAGAAACTGTGGGGCCTGCTGGTTGCT<br>CATCAGCTGGCAGGTCCGCGTGAATGGCAGACGTGGGAGATCGACTTCCTCAAACAGCAGGCGGTGGT<br>CATGGGGATTGCCATTCAGCAGAGCTAA |
| ***HO1*** | ATGAGTGTTAATCTGGCCAGCCAGCTGCGTGAAGGCACCAAAAAAAGCCACAGCATGGCGGAAAATGTTG<br>GCTTTGTGAAATGCTTTCTGAAAGGCGTGGTTGAGAAAAACAGCTACCGCAAACTGGTCGGTAACCTGTA<br>TTTTGTTTACAGCGCGATGGAAGAAGAAATGGCCAAATTTAAAGACCACCCGATCCTGAGCCACATCTATT<br>TCCCGGAGCTGAACCGCAAACAGAGCCTGGAACAGGATCTGCAGTTCTACTATGGCAGCAACTGGCGCC<br>AGGAAGTGAAAATCTCTGCGGCGGGTCAGGCTTATGTTGACCGCGTGCGCCAGGTTGCGGCGACCGCA<br>CCGGAGCTGCTGGTGGCGCACAGCTACACCCGTTATCTGGGTGACCTGTCTGGCGGTCAGATTCTGAAA<br>AAAATTGCGCAGAATGCCATGAACCTGCACGATGGCGGCACCGCGTTCTATGAGTTTGCTGACATCGACG<br>ACGAGAAAGCGTTTAAAAACACCTACCGCCAGGCGATGAACGACCTGCCGATCGACCAGGCGACCGCGG<br>AACGTATTGTTGATGAAGCCAACGATGCGTTTGCCATGAACATGAAAATGTTCAACGAGCTGGAAGGTAAC<br>CTGATTAAAGCGATCGGTATTATGGTGTTCAACAGCCTGACCCGTCGCCGCAGCCAGGGTAGCACTGAAG<br>TTGGTCTGGCAACCAGCGAAGGTTAA |
| ***tetR*** | ATGTCTCGTTTAGATAAAAGTAAAGTGATTAACAGCGCATTAGAGCTGCTTAATGAGGTCGGAATCGAAGGT<br>TTAACAACCCGTAAACTCGCCCAGAAGCTAGGTGTAGAGCAGCCTACATTGTATTGGCATGTAAAAAATAA<br>GCGGGCTTTGCTCGACGCCTTAGCCATTGAGATGTTAGATAGGCACCATACTCACTTTTGCCCTTTAGAAG<br>GGGAAAGCTGGCAAGATTTTTTACGTAATAACGCTAAAAGTTTTAGATGTGCTTTACTAAGTCATCGCGATG<br>GAGCAAAAGTACATTTAGGTACACGGCCTACAGAAAAACAGTATGAAACTCTCGAAAATCAATTAGCCTTTT<br>TATGCCAACAAGGTTTTTCACTAGAGAATGCATTATATGCACTCAGCGCTGTGGGGCATTTTACTTTAGGTT<br>GCGTATTGGAAGATCAAGAGCATCAAGTCGCTAAAGAAGAAAGGGAAACACCTACTACTGATAGTATGCCG<br>CCATTATTACGACAAGCTATCGAATTATTTGATCACCAAGGTGCAGAGCCAGCCTTCTTATTCGGCCTTGAA<br>TTGATCATATGCGGATTAGAAAAACAACTTAAATGTGAAAGTGGGTCTTAA |
| ***mphR*** | ATGCCGCGTCCGAAACTGAAATCTGACGACGAAGTTCTGGAAGCGGCGACCGTTGTTCTGAAACGTTGC<br>GGTCCGATCGAATTCACCCTGTCTGGTGTTGCGAAAGAAGTTGGTCTGTCTCGTGCGGCGCTGATCCAG |

| | |
|---|---|
| | CGTTTCACCAACCGTGACACCCTGCTGGTTCGTATGATGGAACGTGGTGTTGAACAGGTTCGTCACTACC<br>TGAACGCGATCCCGATCGGTGCGGGTCCGCAGGGTCTGTGGGAATTCCTGCAGGTTCTGGTTCGTTCTA<br>TGAACACCCGTAACGACTTCTCTGTTAACTACCTGATCTCTTGGTACGAACTGCAGGTTCCGGAACTGCGT<br>ACCCTGGCGATCCAGCGTAACCGTGCGGTTGTTGAAGGTATCCGTAAACGTCTGCCGCCGGGTGCGCCG<br>GCGGCGGCGGAACTGCTGCTGCACTCTGTTATCGCGGGTGCGACCATGCAGTGGGCGGTTGACCCGGA<br>CGGTGAACTGGCGGACCACGTTCTGGCGCAGATCGCGGCGATCCTGTGCCTGATGTTCCCGGAACACG<br>ACGACTTCCAGCTGCTGCAGCCGCACGCGTAA |
| ***mphA*** | ATGACCGTAGTCACGACCGCCGATACCTCCCAACTGTACGCACTTGCAGCCCGACATGGGCTCAAGCTC<br>CATGGCCCGCTGACTGTCAATGAGCTTGGGCTCGACTATAGGATCGTGATCGCCACCGTCGACGATGGAC<br>GTCGGTGGGTGCTGCGCATCCCGCGCCGAGCCGAGGTAAGCGCGAAGGTCGAACCAGAGGCGCGGGT<br>GCTGGCAATGCTCAAGAATCGCCTGCCGTTCGCGGTGCCGGACTGGCGCGTGGCCAACGCCGAGCTCG<br>TTGCCTATCCCATGCTCGAAGACTCGACTGCGATGGTCATCCAGCCTGGTTCGTCCACGCCCGACTGGGT<br>CGTGCCGCAGGACTCGGAGGTCTTCGCGGAGAGCTTCGCGACCGCGCTCGCCGCCCTGCATGCCGTCC<br>CCATTTCCGCCGCCGTGGATGCGGGGATGCTCATCCGTACACCGACGCAGGCCCGTCAGAAGGTGGCC<br>GACGACGTTGACCGCGTCCGACGCGAGTTCGTGGTGAACGACAAGCGCCTCCACCGGTGGCAGCGCTG<br>GCTCGACGACGATTCGTCGTGGCCAGATTTCTCCGTGGTGGTGCATGGCGATCTCTACGTGGGCCATGT<br>GCTCATCGACAACACGGAGCGCGTCAGCGGGATGATCGACTGGAGCGAGGCCCGCGTTGATGACCCTG<br>CCATCGACATGGCCGCGCACCTTATGGTCTTTGGTGAAGAGGGGCTCGCGAAGCTCCTCCTCACGTATG<br>AAGCGGCCGGTGGCCGGGTGTGGCCGCGGCTCGCCCACCACATCGCGGAGCGCCTTGCGTTCGGGGC<br>GGTCACCTACGCACTCTTCGCCCTCGACTCGGGTAACGAAGAGTACCTCGCTGCGGCGAAGGCGCAGCT<br>CGCCGCAGCGGAATGA |

**Table S3:** List of primers used in this study.

| PRIMER NAME | SEQUENCE (5’ – 3’) |
|---|---|
| Vector CsgA fw | CTCGAGTAAGGATCTCCAGGC |
| Vector CsgA rev | GTACTGATGAGCGGTCGC |
| Vector CsgA palette fw | CTCGAGTAAGGATCTCCA |
| Vector CsgA palette rev | TAAACAAAATTATTTCTAGAGG |
| mScarlet3, mCherry fw | TCTAGAAATAATTTTGTTTAAACGAAAGGAGAAAACG<br>A |
| mCherry rev | CCTGGAGATCCTTACTCGAGTTACTTGTATAATTCAT<br>CCATACC |
| mScarlet3 rev | CCTGGAGATCCTTACTCGAGTTAGCTTCCACCTGAG<br>C |
| Protein fusion (common) fw | CTCGAGTAAGGATCTCCA |
| Protein fusion (common) rev | CCTGGAGATCCTTACTCGAG |
| mCardinal:mScarlet3, mLemon:mScarlet3 fw | GGATGGATGAACTGTACAAAAGAAAACGAATGGACT<br>CAACA |
| mCardinal fusion rev | TTTGTACAGTTCATCCATCC |
| mCardinal:mChartreuse fw | GGATGGATGAACTGTACAAATATACCACGATGAGCA<br>AAGG |
| mLemon/mChartreuse fusion rev | TTTGTACAGTTCATCCATGC |
| mLemon:mCherry fw | GGATGGATGAACTGTACAAAGAAAACGAAATGGTTT<br>CAAAGG |
| mJuniper:mScarlet3 fw | GAATGGATGAATTATACAAAAGAAAACGAATGGACTC<br>AACA |
| mJuniper:mScarlet3 rev | TTTGTATAATTCATCCATTCCG |
| mLemon:mCardinal fw | GGATGGATGAACTGTACAAGAATACCACGATGGTGT<br>CAA |
| mChartreuse:mScarlet3 fw | GCATGGATGAATTGTACAAAAGAAAACGAATGGACT<br>C |
| mChartreuse:mScarlet3 rev | TTTGTACAATTCATCCATGC |
| mCardinal:PSmOrange fw | GGATGGATGAACTGTACAAATATACCACGATGGTCA<br>GTAA |

| | |
| --- | --- |
| mCardinal:mScarlet3:mChartreuse fw | GCATGGATGAATTGTACAAAAGAAAACGAATGGACTCAACA |
| mCardinal:mScarlet3:mChartreuse rev | TTTGTACAATTCATCCATGC |
| Electra2:mChartreuse fw | GCATGGATGAATTGTACAAATATACCACGATGGTTAGC |
| mJuniper:mLemon fw | GGATGGATGAACTGTACAAATATACCACGATGTCGAAAGG |
| Sensor vector fw | ATGAAACTTTTAAAAGTAGCAGC |
| Sensor vector rev | CACTTTTCGGGGAAATGT |
| TagRFP657 sensor fw | TAAGGAGATATACCACGATGTCA |
| mCherry sensor | TAAGGAGATATACCACGATGGTTTCAAAGGGTGAAG |
| Reporter sensor (common) rev | CATCGTGGTATATCTCCT |

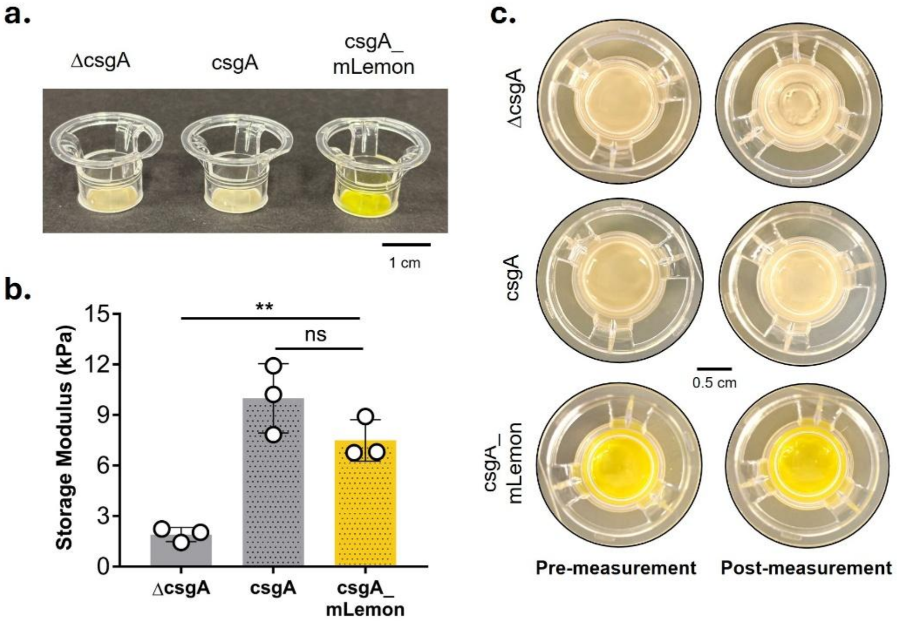


**Figure S1. Rheological characterization of living materials.** (**a**) Images of living materials after growing in plate inserts for 3 days at 25 °C. (**b**) Storage modulus of living materials lacking the csgA gene (ΔcsgA), expressing csgA (csgA), and co-expressing csgA and mLemon (csgA_mLemon) ($n = 3$, mean ± SD, one-way ANOVA followed by Tukey’s multiple-comparisons test). (**c**) Images of living materials in the plate inserts before and after the rheological measurements. Statistical significance is denoted as: ns (not significant), and ** ($p < 0.01$).

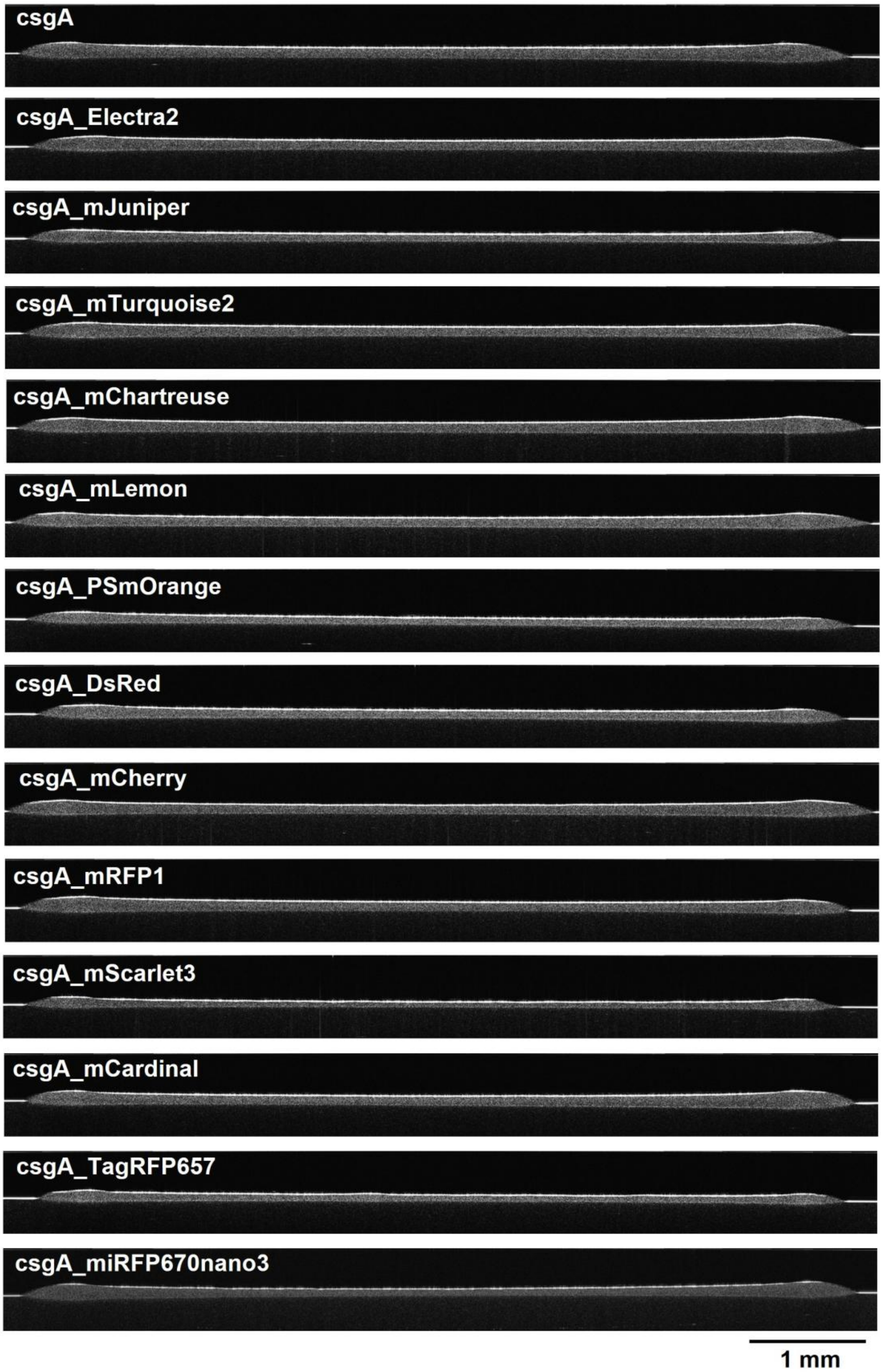


**Figure S2. Thickness of the living material.** Representative OCT cross-sectional images of the living materials after growing for 2 days at 25 °C.

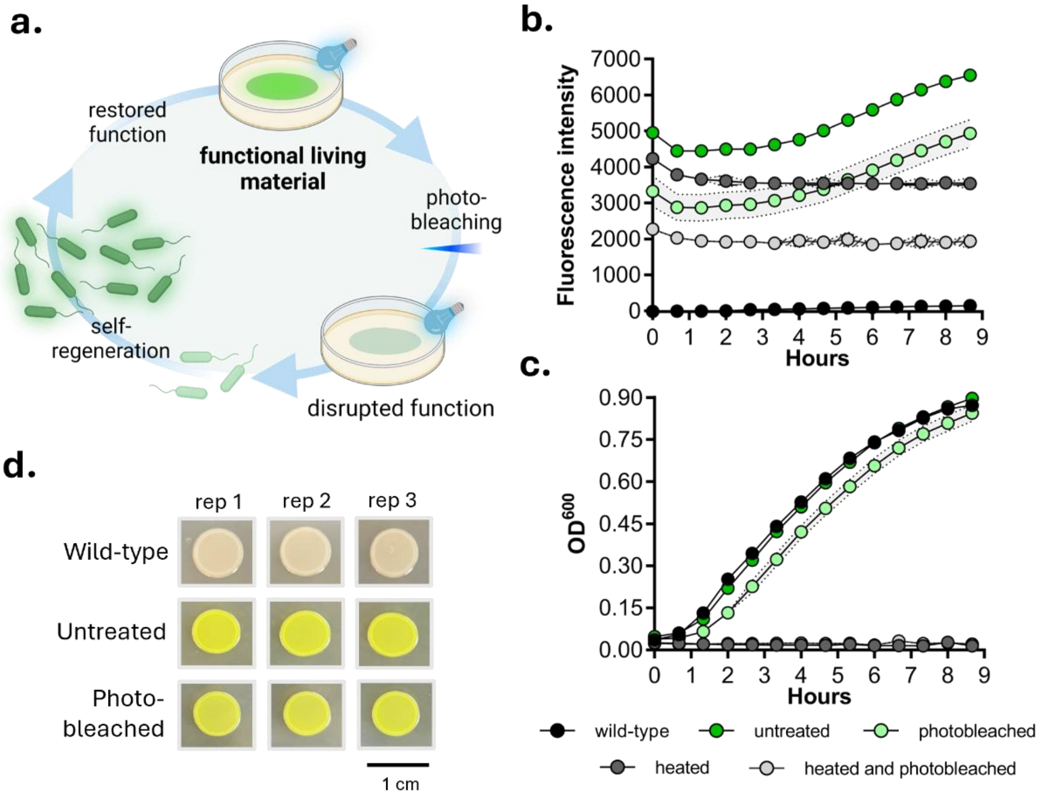


**Figure S3. Self-regeneration of optical function in living materials.** (**a**) Self-regeneration cycle. Scheme illustrating the self-regeneration cycle, in which a functional (fluorescent) living material loses its optical function upon photobleaching and restores it through regrowing and *de novo* production of fluorescent proteins. (**b**) Fluorescence time-course. Fluorescence intensity of the mChartreuse-expressing living materials over time, for untreated, photobleached, heated, heated and photobleached, and wild-type (non-fluorescent) conditions ($n = 3$, mean (solid line) ± SD (dotted line)). (**c**) Growth time-course. Optical density at 600 nm of the same living materials over time, for untreated, photobleached, heated, heated and photobleached, and wild-type conditions ($n = 3$, mean (solid line) ± SD (dotted line)). Heat and photobleaching conditions are detailed in the Methods section. (**d**) Color recovery in living materials. Images of the living materials (wild-type, untreated, and photobleached) after 3 days of growth at 25 °C. The samples are the same ones used in the kinetics measurements (panels b, c). The heated and heated-and-bleached conditions did not grow and are therefore not shown ($n = 3$).

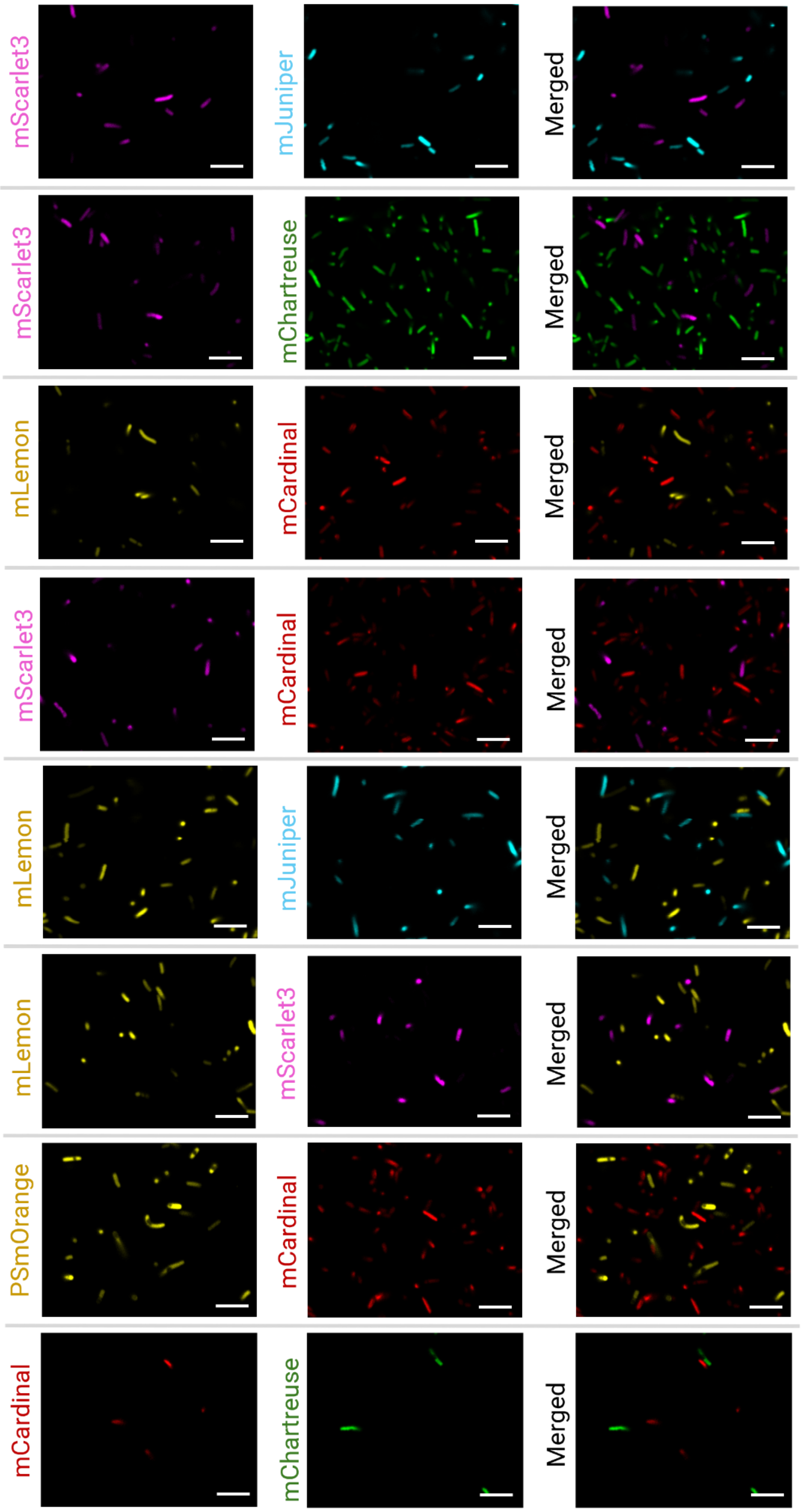

mScarlet3
mJuniper
Merged
mScarlet3
mChartreuse
Merged
mLemon
mCardinal
Merged
mScarlet3
mCardinal
Merged
mLemon
mJuniper
Merged
mLemon
mScarlet3
Merged
PSmOrange
mCardinal
Merged
mCardinal
mChartreuse
Merged

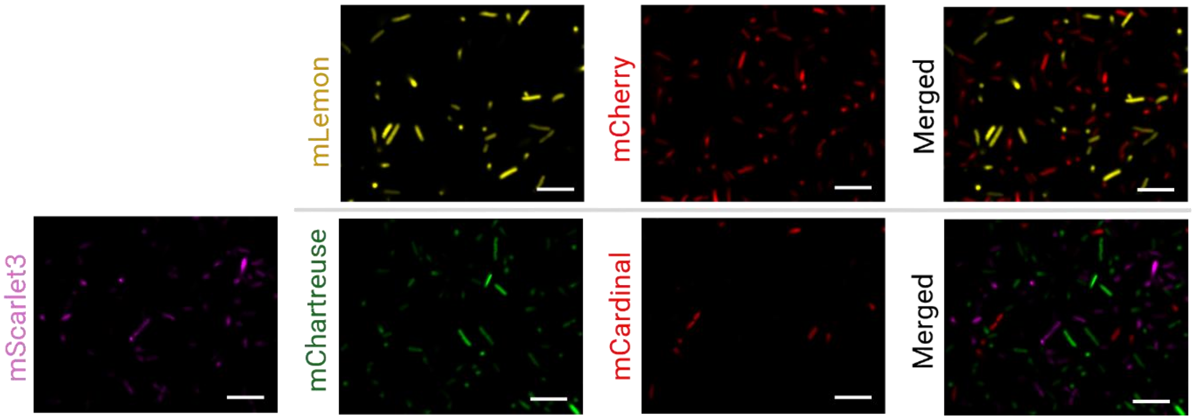


**Figure S4. Single-reporter co-culture controls**. Fluorescence microscopy of co-cultures in which two or three *E. coli* strains, each producing one of the two or three indicated fluorescent proteins, were mixed and imaged. Co-cultures were used to establish sequential acquisition settings, which were also applied to the corresponding fluorescent protein fusions (Fig. 2c, Fig. 2e, and Fig. S5) to prevent fluorescence bleed-through. For each pair or combination, the individual single-reporter channels and their merged images are shown. Scale bars = 5 µm.

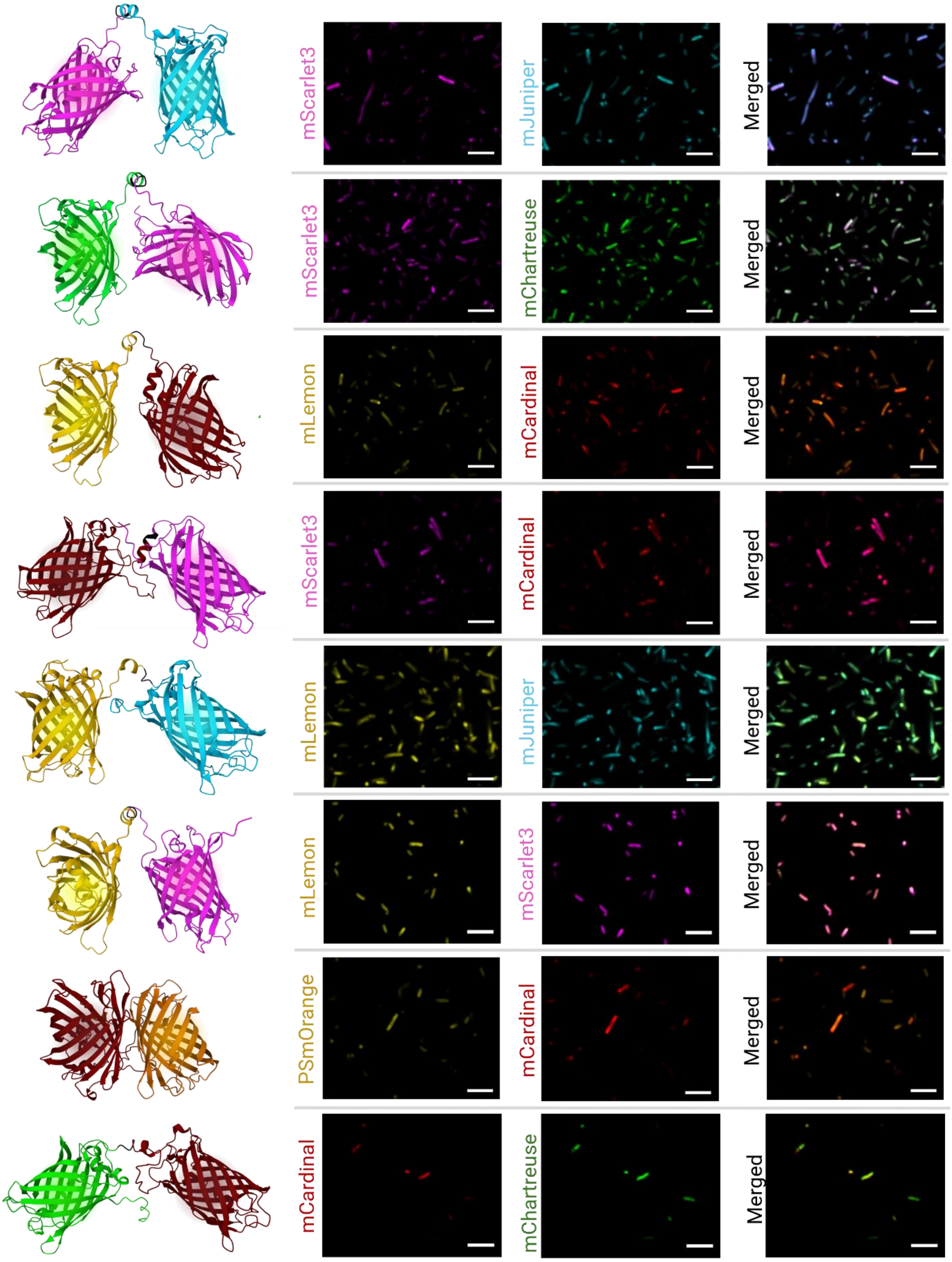


**Figure S5. Fluorescent protein fusions.** AlphaFold3 protein structure predictions (left) and fluorescence microscopy images of *E. coli* cells producing the fluorescent protein fusions. For each fusion, the two single-reporter channels and the merged channels are shown, with each channel labeled by the corresponding fluorescent protein. Scale bars = 5 µm.

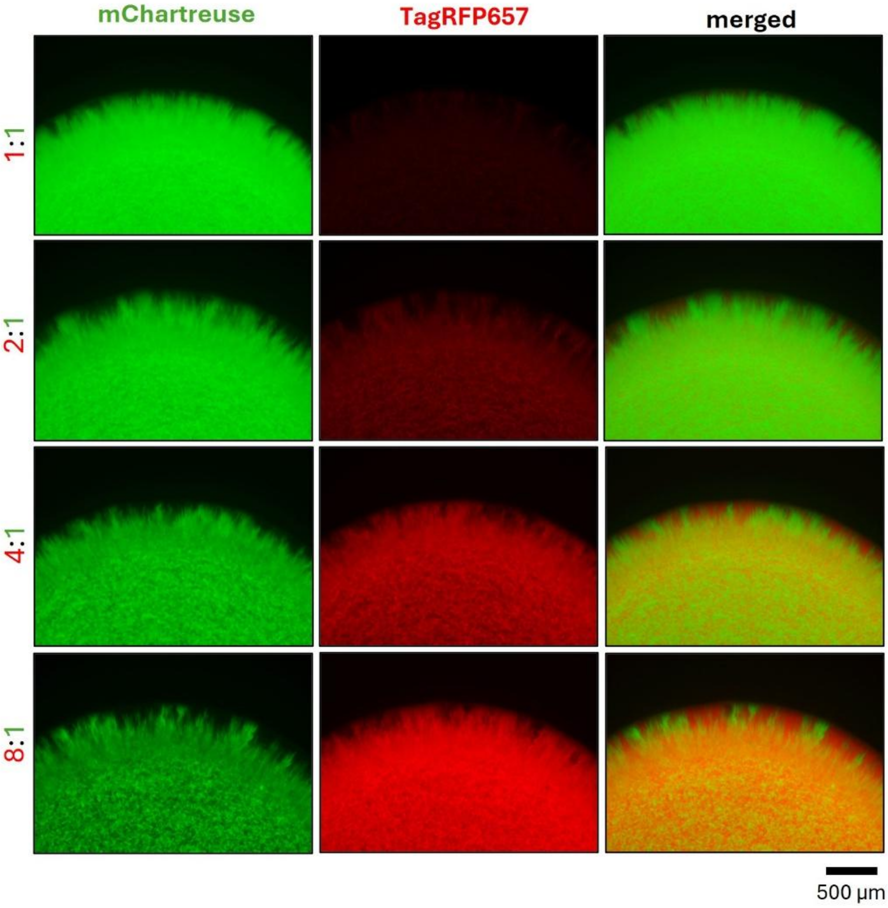

mChartreuse
TagRFP657
merged
1:1
2:1
4:1
8:1
500 µm


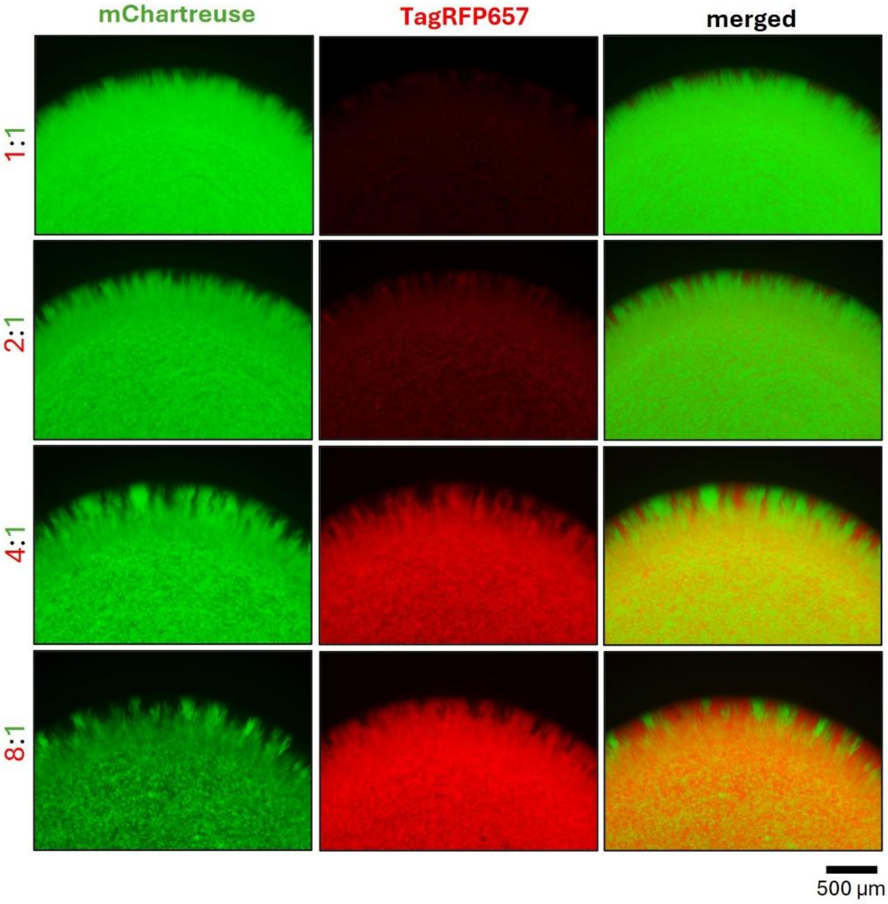

mChartreuse
TagRFP657
merged
1:1
2:1
4:1
8:1
500 µm

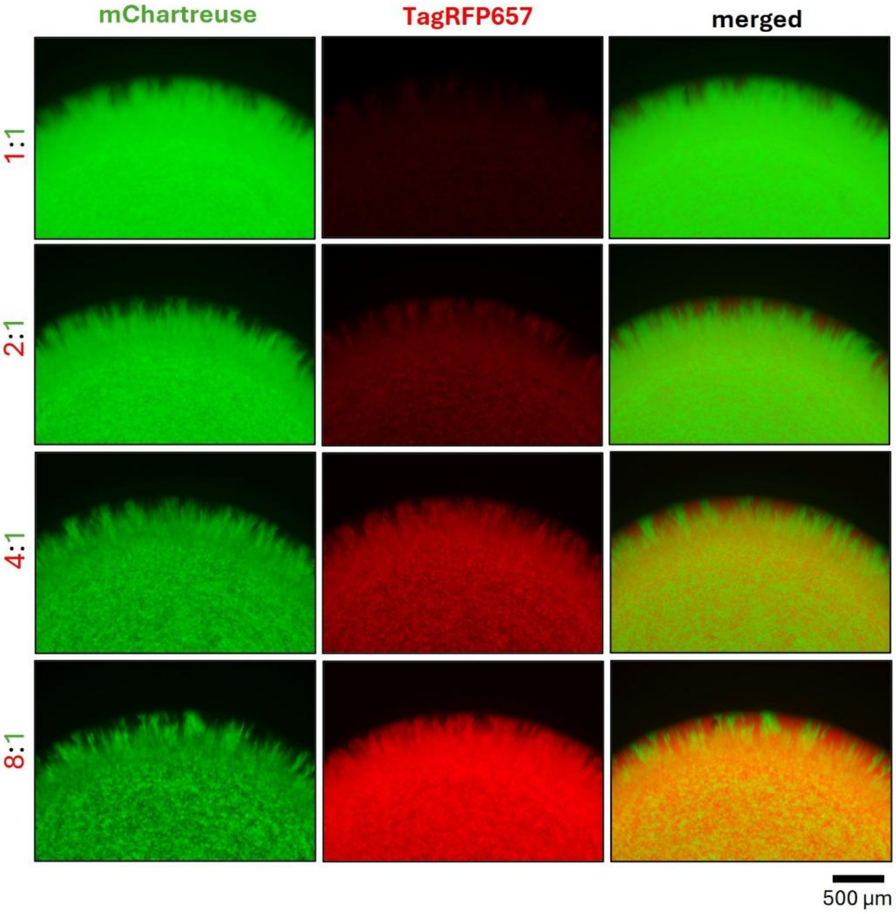


**Figure S6. Living material co-cultures.** Fluorescence microscopy images of living materials ($n = 3$) based on co-cultures of mChartreuse (green) and TagRFP657 (red) seeded at different ratios and grown for 2 days at 25 °C.

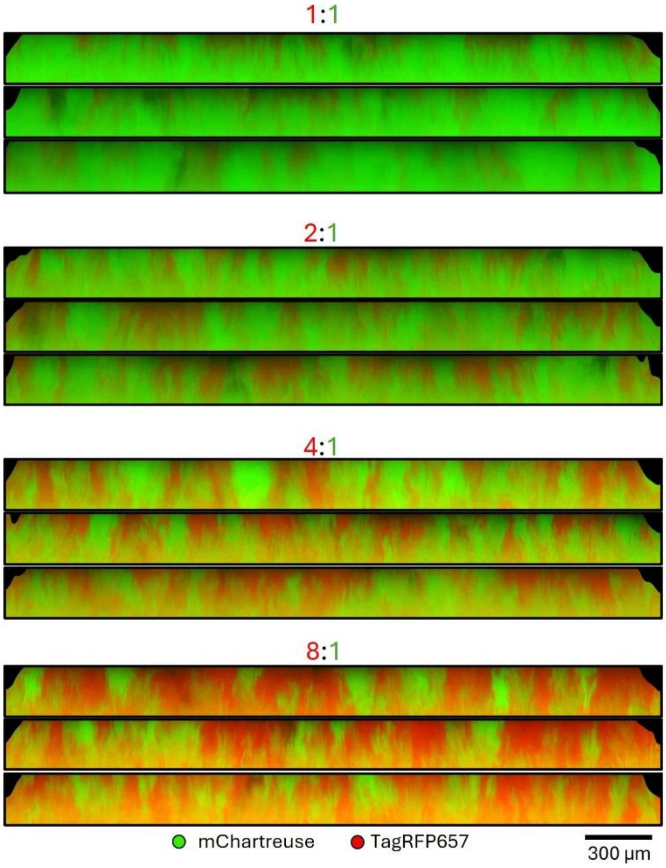


**Figure S7. Expanding frontiers of living material co-cultures.** Fluorescence microscopy images of the expanding frontiers of living materials ($n = 3$) generated by co-cultures of mChartreuse (green) and TagRFP657 (red) seeded at different ratios and grown for 2 days at 25 °C.

**Table S4:** RGB values and CIELAB coordinates of the colors shown in Figure S8.

| Position | Strategy | Proteins | R | G | B | L* | a* | b* | C* |
|---|---|---|---|---|---|---|---|---|---|
| A1 | single | Electra2 | 250 | 228 | 174 | 91.2 | -0.3 | 29.1 | 29.1 |
| A2 | co-culture | mChartreuse, TagRFP657 (2:1) | 200 | 215 | 0.5 | 82.3 | -25.3 | 81.7 | 85.5 |
| A3 | single | mChartreuse | 238 | 248 | 4.3 | 94 | -25.2 | 91.3 | 94.7 |
| A4 | fusion | mCardinal:PSmOrange | 181 | 41 | 117 | 42.3 | 60.6 | -9.4 | 61.3 |
| A5 | co-culture | PSmOrange, TagRFP657 | 193 | 72 | 77 | 47.6 | 48.8 | 23.1 | 54 |
| A6 | co-culture | mCardinal, Electra2 (1:3) | 148 | 153 | 173 | 63.4 | 2.4 | -11 | 11.3 |
| B1 | co-culture | Electra2, TagRFP657 (3:1) | 190 | 171 | 144 | 70.9 | 2.6 | 16.4 | 16.6 |
| B2 | co-culture | mCardinal, mLemon | 183 | 203 | 73 | 78 | -24.2 | 60.3 | 65 |
| B3 | fusion | mLemon:mJuniper | 255 | 255 | 0.2 | 97.1 | -21.6 | 94.5 | 96.9 |
| B4 | single | mCherry | 177 | 6 | 156 | 41 | 71.1 | -35.3 | 79.4 |
| B5 | fusion | mChartreuse:mScarlet3:mCardinal | 225 | 126 | 138 | 64 | 39.4 | 10.6 | 40.8 |
| B6 | single | miRFP670nano3 | 123 | 186 | 165 | 70.9 | -24.9 | 4.3 | 25.2 |
| C1 | co-culture | TagRFP657, mChartreuse:mCardinal | 133 | 111 | 91 | 48.4 | 5.5 | 14.4 | 15.4 |
| C2 | co-culture | mJuniper, miRFP670nano3 | 139 | 181 | 87 | 68.9 | -29.8 | 43 | 52.3 |
| C3 | single | mLemon | 255 | 228 | 0.4 | 90.2 | -8.4 | 89.4 | 89.8 |
| C4 | fusion | mLemon:mCherry | 203 | 0.1 | 90 | 43.4 | 70.4 | 9.7 | 71.1 |
| C5 | fusion | mCardinal:mScarlet3 | 200 | 117 | 210 | 61.4 | 46.8 | -34.6 | 58.2 |
| C6 | co-culture | miRFP670nano3, mCardinal | 131 | 168 | 194 | 67.1 | -6.3 | -17.4 | 18.5 |
| D1 | fusion | mChartreuse:mCardinal | 140 | 117 | 81 | 50.6 | 3.7 | 23.2 | 23.5 |
| D2 | co-culture | mChartreuse, mCardinal | 127 | 154 | 61 | 59.9 | -24 | 44.7 | 50.7 |
| D3 | co-culture | mChartreuse, PSmOrange | 255 | 163 | 1 | 74.5 | 25 | 78.6 | 82.4 |
| D4 | single | mScarlet3 | 255 | 2 | 161 | 56 | 87.1 | -14 | 88.3 |
| D5 | fusion | mLemon:mCardinal | 139 | 61 | 141 | 39.2 | 44.7 | -29.6 | 53.6 |
| D6 | co-culture | mCardinal, Electra2 (1:2) | 139 | 138 | 203 | 59.9 | 15.4 | -33.4 | 36.8 |
| E1 | co-culture | mChartreuse:mCardinal, mLemon:mCherry | 149 | 97 | 89 | 46.5 | 20.1 | 13.3 | 24.1 |
| E2 | co-culture | TagRFP657, miRFP670nano3 | 112 | 132 | 119 | 53.3 | -10 | 4.6 | 11 |
| E3 | single | PSmOrange | 255 | 89 | 18 | 60.3 | 60.6 | 66.8 | 90.2 |
| E4 | fusion | mJuniper:mScarlet3 | 255 | 3 | 40 | 53.5 | 80.4 | 53.5 | 96.6 |
| E5 | single | TagRFP657 | 62 | 37 | 59 | 18.6 | 16 | -9.3 | 18.5 |
| E6 | single | mCardinal | 90 | 65 | 192 | 37.4 | 43.7 | -63.2 | 76.8 |

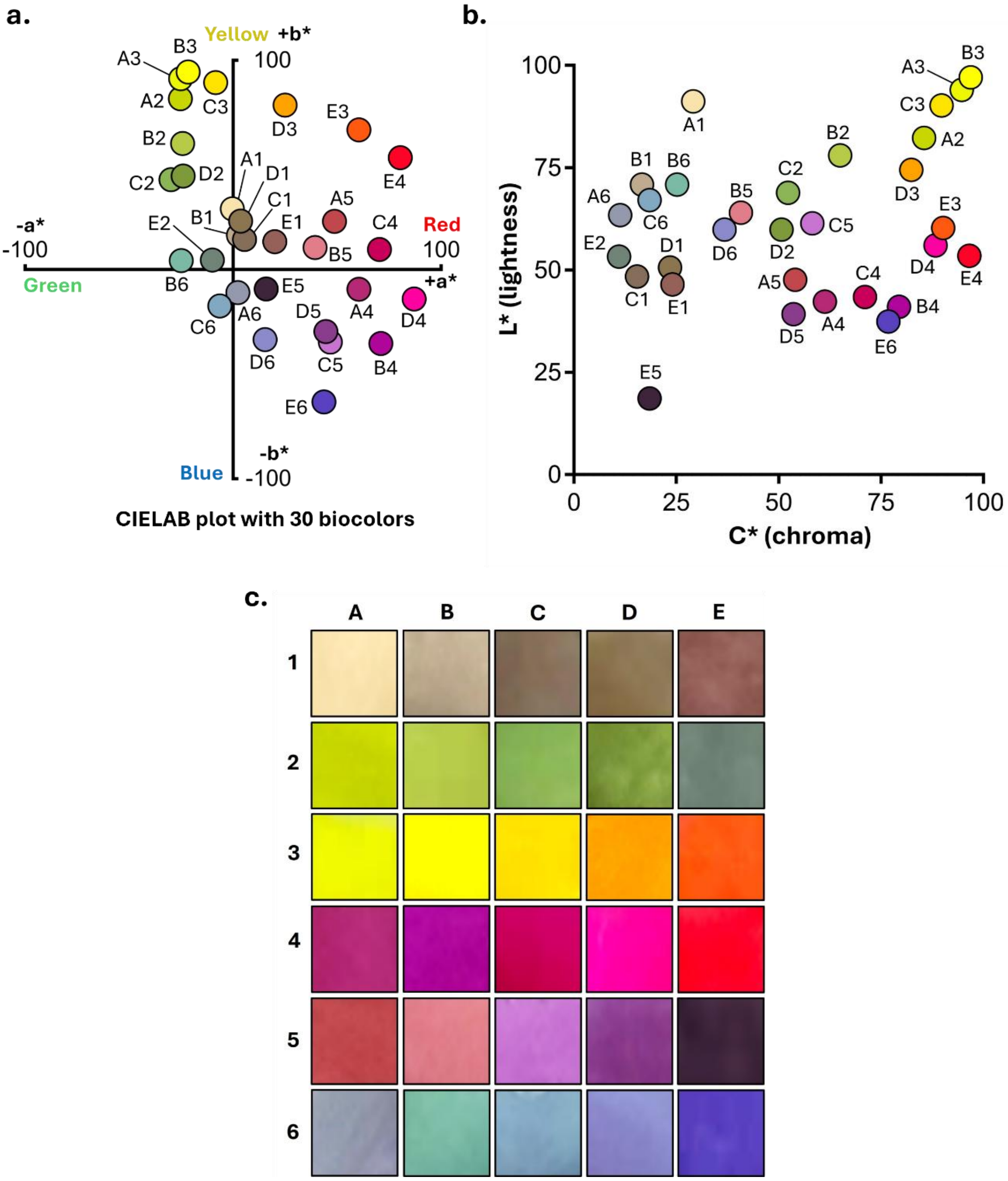



**Figure S8. Quantification of the living material color palette.** (**a**) Distribution of the 30 biocolors in the CIELAB color space plotted as a* vs b* (the labeled version of the plot shown in Figure 3f). (**b**) Distributions of the 30 biocolors in the CIELAB color space, plotted as lightness (L*) vs chroma (C*), determined as described in the methods. (**c**) Array of 30 biocolors generated in this study, produced using single and chimeric fluorescent proteins, and co-cultures of multiple strains. Living materials were grown on YESCA agar for 3 days at 25 °C and imaged under ambient light. For each color, the corresponding composition, its RGB values, and its CIELAB coordinates (a*, b*, L*, and C*) are listed in Table S4.

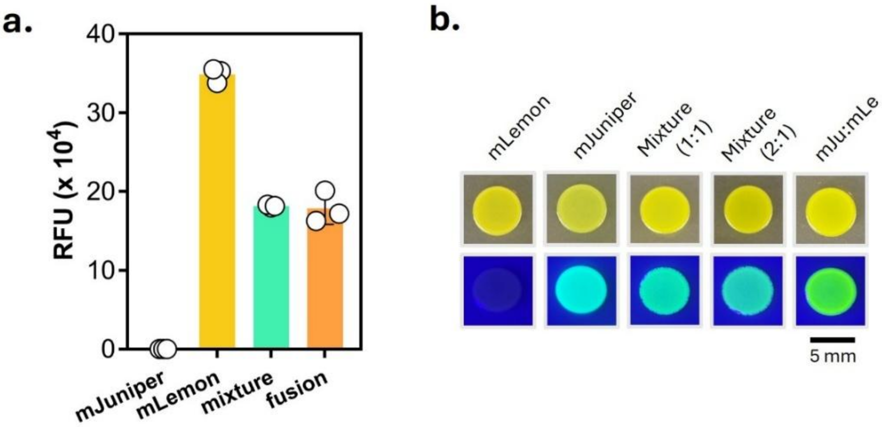


**Figure S9**. **Characterization of living materials containing mLemon and mJuniper**. (**a**) Plot showing the quantification of fluorescence (RFU) as a measure of mLemon (acceptor) signal in the indicated living materials ($n = 3$, mean ± SD). (**b**) Images of colored living materials based on mLemon, mJuniper, the mixture of both at 1:1 and 2:1 (2 = mJuniper), and the mJuniper:mLemon fusion, imaged under ambient light (top) and violet light (405 nm, exposure time = 1/40 s).

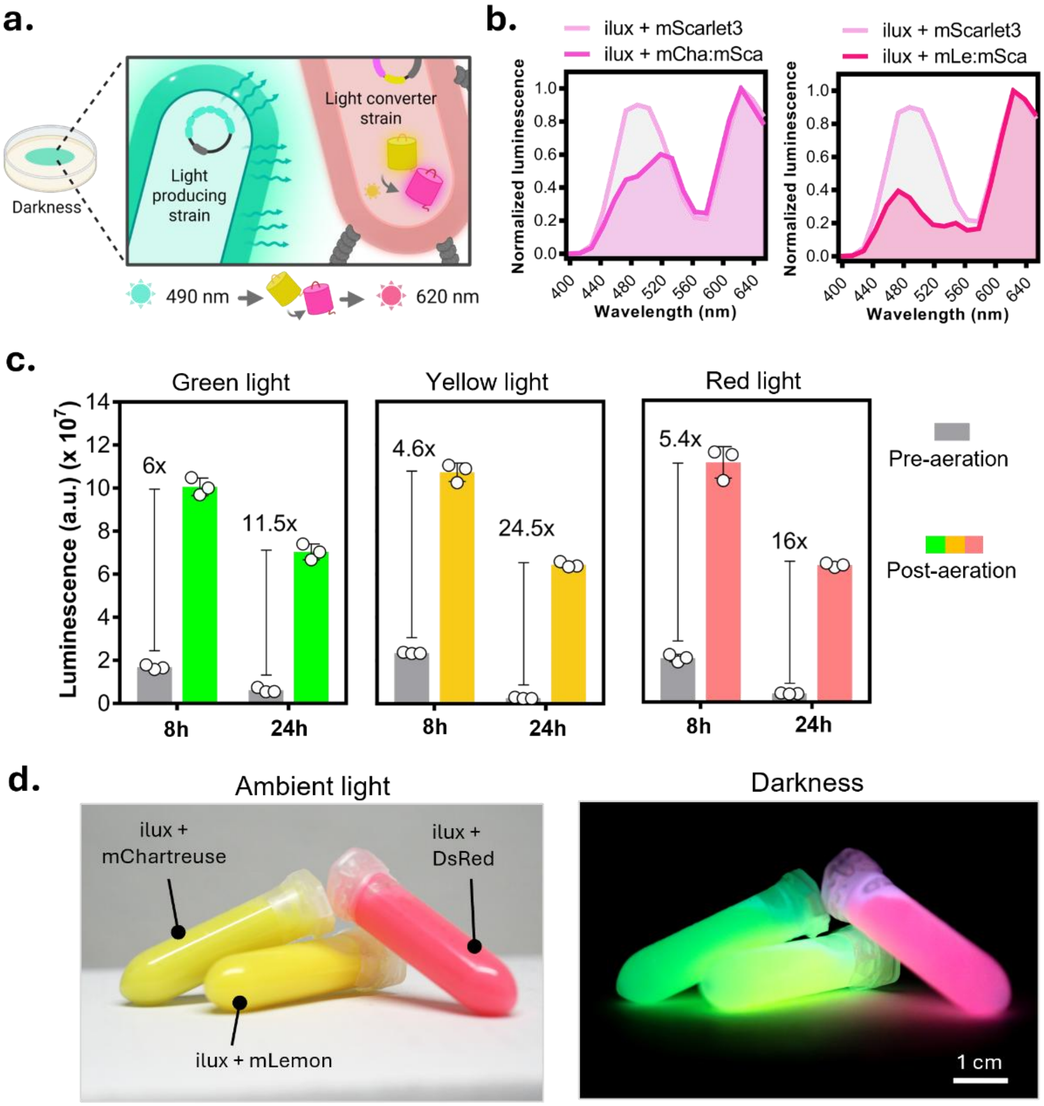


**Figure S10. Multicolor self-luminescent light production with living materials.** (**a**) Division-of-labor strategy to generate fluorescence-emitting living materials via self-luminescent bacteria and fusion protein-expressing living materials. (**b**) Plots showing the shifts in the luminescence spectra when the ilux bacteria were grown with mScarlet3, mChartreuse:mScarlet3, and mLemon:mScarlet3-expressing living materials (mCha:mSca and mLe:mSca, respectively) ($n = 1$). All values were normalized to the maximum bioluminescence intensity for each sample. (**c**) Effect of aeration (pipetting 10 times) prior to taking the luminescence measurements. The plots show the peak values in green (533 nm), yellow (548 nm) and red (623 nm) luminescence at both 8 and 24 h timepoints before and after pipetting the samples ($n = 3$, mean ± SD). (**d**) Images in both ambient light and darkness of 2-mL tubes containing ilux-expressing bacteria mixed with mChartreuse, mLemon, and DsRed. Exposure time = 1 s.

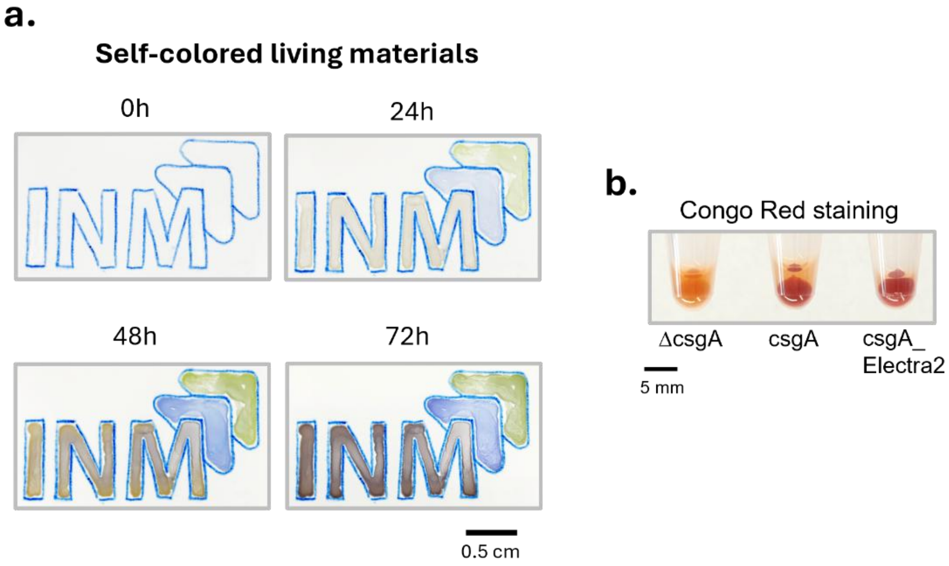


**Figure S11**. **Self-colored living materials expressing curli fibers.** (**a**) Images of the INM logo painted with self-colored living materials at 0, 24, 48, and 72 hours of growth at 25 °C. (**b**) Congo Red staining assay for the Electra2-expressing living materials.

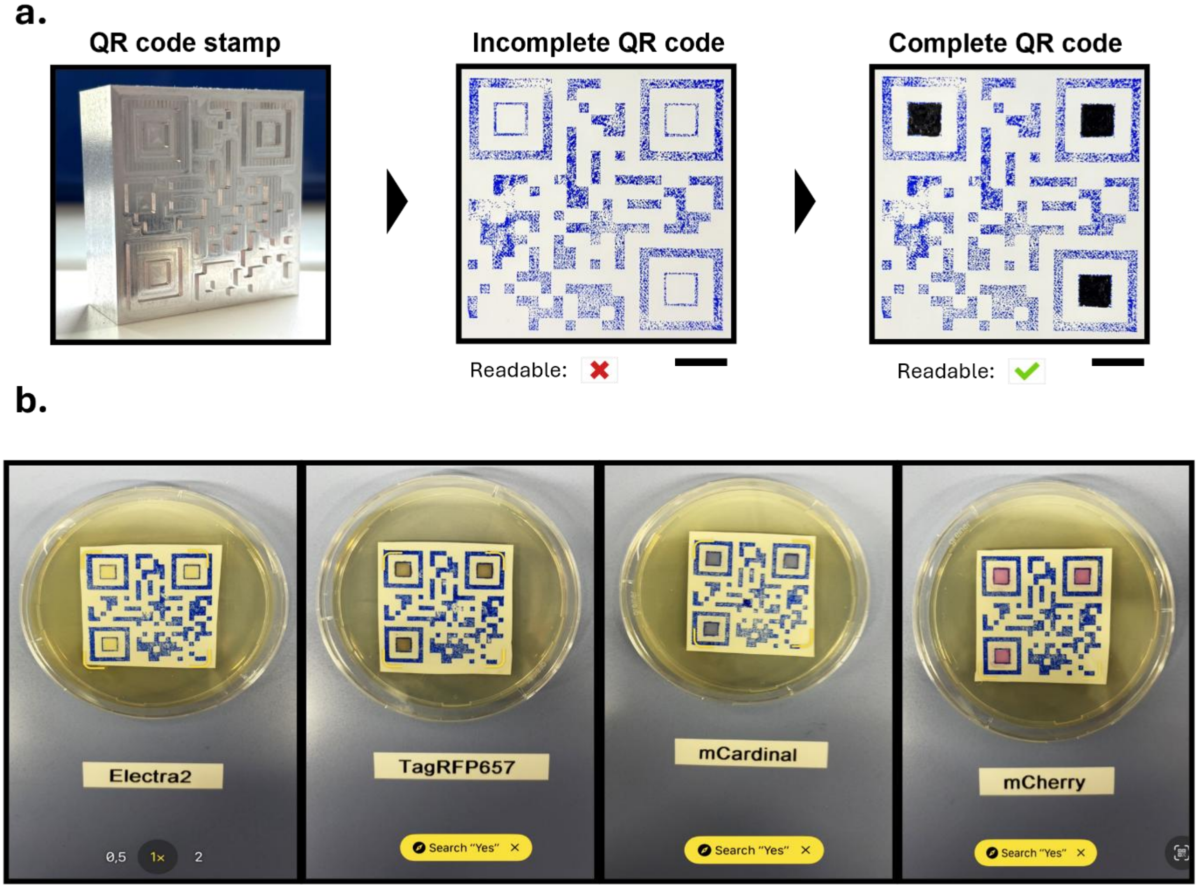


**Figure S12**. **QR-code patterning.** (**a**) Validation of the QR-completion principle with ink. A CNC-machined aluminum stamp (5 x 5 cm) reproduces the QR code except for its finder patterns. Stamping blue ink onto a nitrocellulose membrane produced an incomplete, unreadable code. The code becomes scannable only after the finder patterns are filled in. The QR code decodes to ‘Yes’. Scale bars = 1 cm. (**b**) Smartphone scanning of the completed QR codes. Screenshots acquired while pointing a standard smartphone camera (iPhone 15) at the QR codes seeded with living materials expressing Electra2, mCherry, mCardinal, or TagRFP657 (membranes as in Figure 6). The QR code encodes the text ‘Yes’.

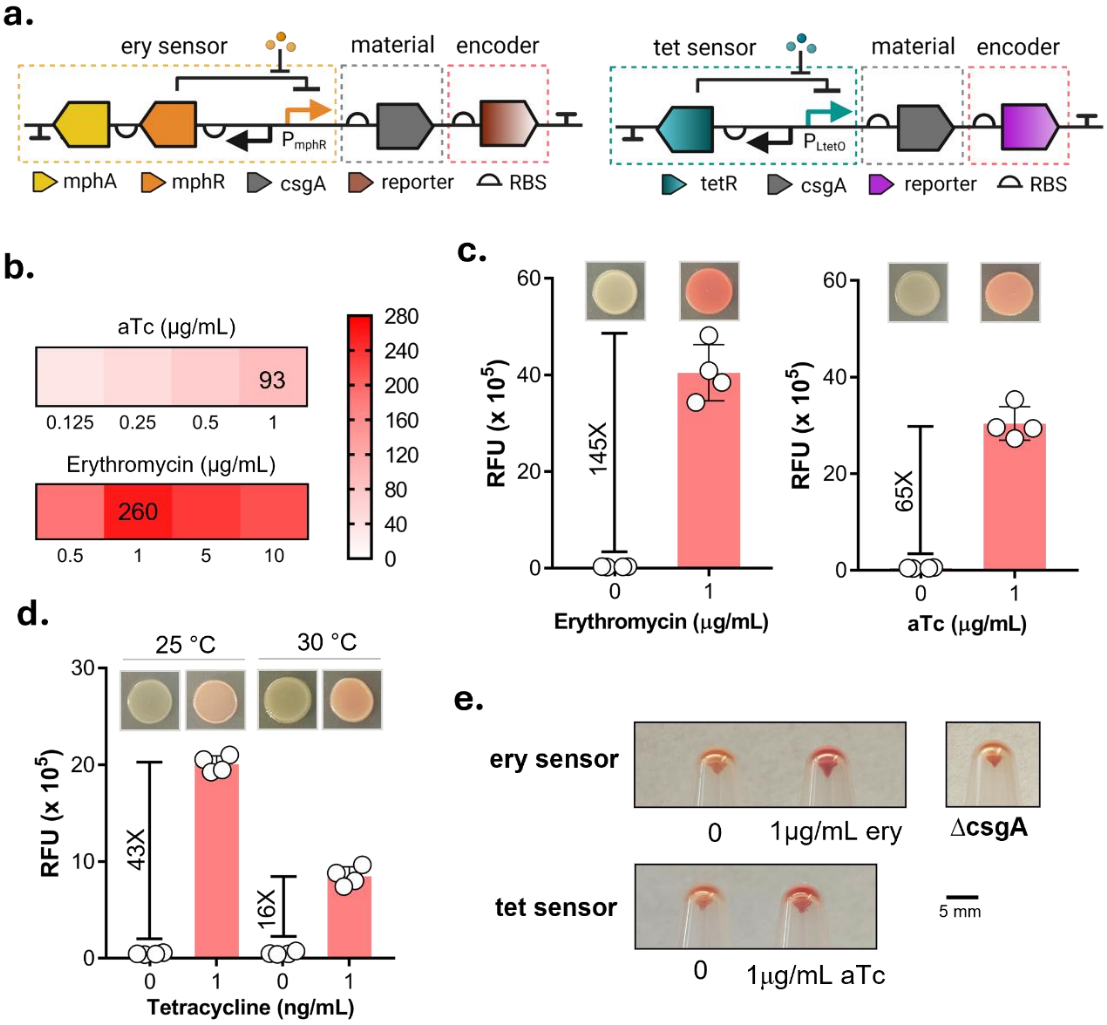



**Figure S13**. **Development of living material biosensors.** (**a**) Genetic circuits of the erythromycin (left) and tetracycline (right) sensors. (**b**) Heat maps showing the dynamic ranges of the ery and tet biosensors under different concentrations of ery and aTc, respectively, at 25 °C. (**c**) Fluorescence (RFU) of the ery and tet sensors without or with 1 µg/mL of ery (left) and aTc (right) at 30 °C ($n = 4$, mean ± SD). The reporter is DsRed, and the fold-changes are indicated. The insets show representative images of the uninduced and induced living materials. (**d**) Fluorescence (RFU) of the tet sensor without or with 1 µg/mL of tet at 25 and 30 °C ($n = 4$, mean ± SD). The reporter is DsRed, and the fold-changes are indicated. The insets show representative images of the uninduced and induced living materials at 25 and 30 °C. (**e**) Curli fiber detection. Images showing the Congo Red staining assay for the induced and uninduced conditions of the ery and tet sensors. The strain lacking *csgA* gene represents the negative control.

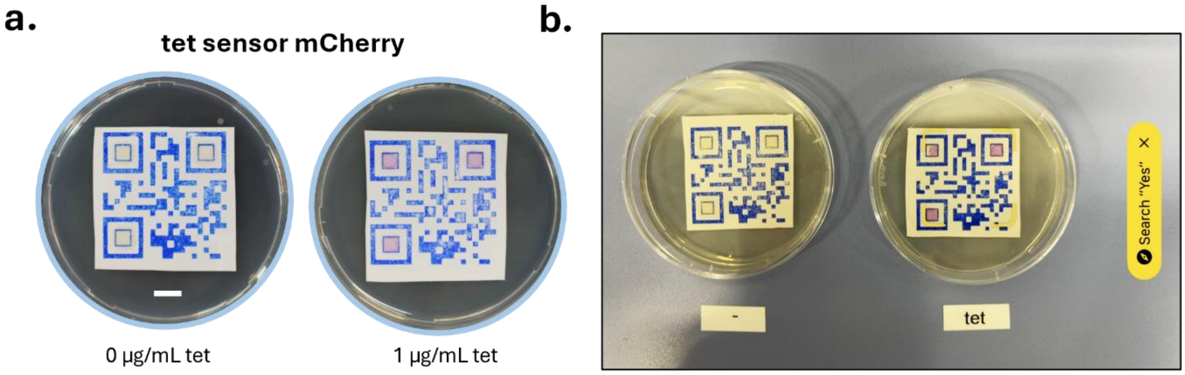


**Figure S14. Tetracycline detection by the tet sensor.** (**a**) QR codes produced by tet-sensor mCherry living materials grown with 0 or 1 µg/mL tetracycline (tet). Scale bar = 1 cm. (**b**) Screenshot of a standard smartphone camera (iPhone 15) pointed at QR codes produced in the absence (−) or presence of 1 µg/mL tetracycline (tet). The QR code encodes the text ‘Yes’. Panels (a) and (b) correspond to independent replicates.

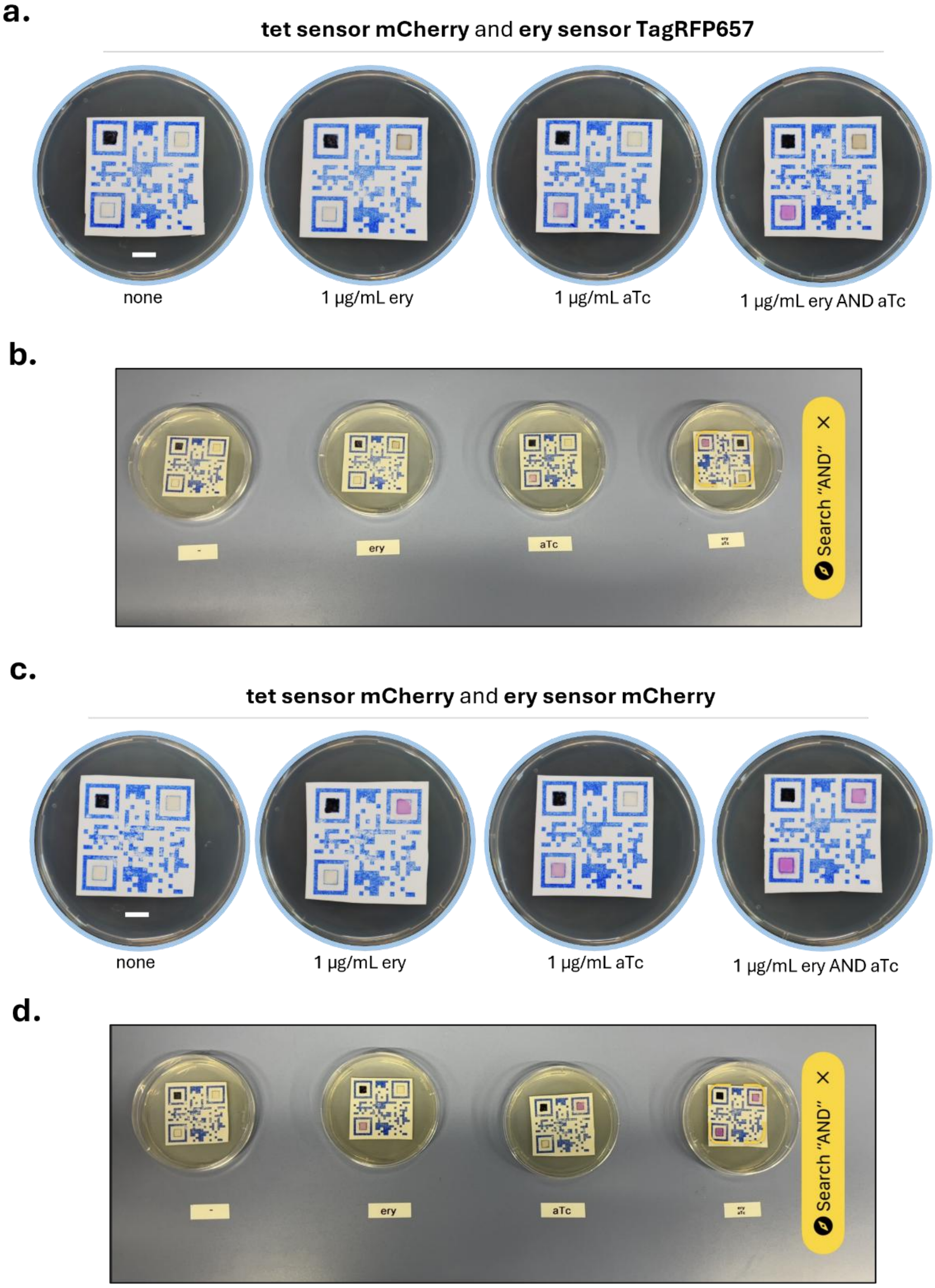



**Figure S15. Population-level AND-gate biosensing with two ery-sensor reporters.** (**a**) QR codes produced by the ery sensor TagRFP657 and the tet sensor mCherry, spotted on two separate finder patterns and grown with no analyte (−), 1 µg/mL ery, 1 µg/mL aTc, or 1 µg/mL ery together with 1 µg/mL aTc. Scale bar = 1 cm. (**b**) Photograph of a standard smartphone (iPhone 15) scanning the plates shown in (a). The QR code encodes the text ‘AND’. (**c**) As in (a), but with the ery sensor mCherry and the tet sensor mCherry. Scale bar = 1 cm. (**d**) Photograph of a standard smartphone scanning the plates shown in (c). The QR code encodes the text ‘AND’. Plates in (a,b) and (c,d) correspond to Movies S1 and S2, respectively.

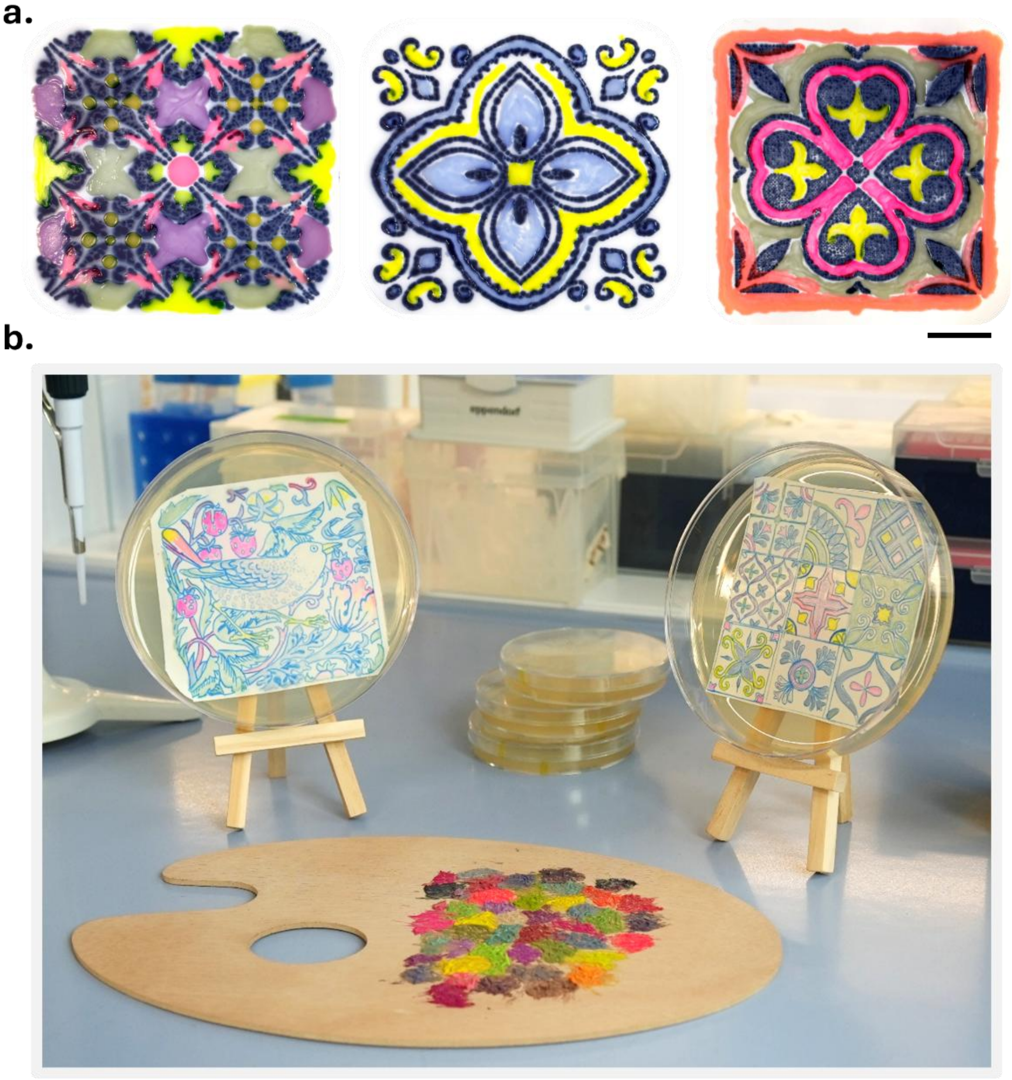


**Figure S16**. **Colored living materials for BioArt.** (**a**) High-resolution multicolor mosaics. Alhambra-inspired designs created by inoculating self-coloring living materials onto nitrocellulose membranes in defined spatial patterns. Scale bar = 1 cm. (**b**) Living-material artworks and bio-paint palette. Additional artistic designs produced with the same platform, alongside a painter’s palette on which samples of different colored materials were arranged, conceptually representing them as “bio-paints”. Living materials were incubated for 3 days at 25 °C and imaged under ambient light.

### Supporting Movies

**Movie S1. Smartphone scanning of the population-level AND-gate QR codes (ery sensor TagRFP657).** The ery sensor (TagRFP657) and the tet sensor (mCherry) were spotted on two separate finder patterns, and, after 2 days of growth, the resulting QR codes were scanned with a standard smartphone camera (iPhone 15) under four conditions: no analyte, 1 µg/mL ery, 1 µg/mL aTc, and 1 µg/mL ery together with 1 µg/mL aTc. The QR code encodes the text ‘AND’.

**Movie S2. Smartphone scanning of the population-level AND-gate QR codes (ery sensor mCherry).** The ery sensor (mCherry) and the tet sensor (mCherry) were spotted on two separate finder patterns, and after 2 days of growth, the resulting QR codes were scanned with a standard smartphone camera under four conditions: no analyte, 1 µg/mL ery, 1 µg/mL aTc, and 1 µg/mL ery together with 1 µg/mL aTc. The QR code encodes the text ‘AND’.
